# Matrix Stiffness Controls Hemidesmosomes in Breast Cancer Cells: a Tensin-4–Keratin Axis in Mechanoregulation of Malignancy

**DOI:** 10.64898/2026.12.18.775078

**Authors:** Feifei Yan, Ziyi Li, Sara Göransson, Jianjiang Hu, Rongrong Fan, Arnoud Sonnenberg, Staffan Strömblad

**Author notes:** Corresponding author: Staffan Strömblad.

## Abstract

Hemidesmosomes link the basement membrane to the keratin intermediate filament network. Whether mechanical cues such as matrix stiffness may regulate hemidesmosomes, and how this may relate to the mechanoregulation of cancer malignancy, are poorly understood. Here we show that matrix stiffness increases hemidesmosome abundance in breast cancer cells grown on reconstituted basement membrane at pathophysiological stiffness. At 5-8 kPa, resembling breast cancer, Tensin-4 is upregulated compared with 400-500 Pa (normal breast) and localizes predominantly at hemidesmosomes, where it is required for their integrity. Tensin-4 depletion also disrupted the keratin network and suppressed the stiffness-induced malignant phenotype, as did treatment with the intermediate filament-disrupting drug withaferin A, consistent with Tensin-4 promoting malignancy at least in part through the keratin network. These findings identify Tensin-4 as a stiffness-regulated component that is required for maintenance of hemidesmosomes and the keratin network and for stiffness-induced malignancy of breast cancer cells.

## Introduction

The extracellular matrix (ECM) is a dynamic scaffold that governs tissue architecture and cell behavior through biochemical and biomechanical cues. In breast cancer, the ECM is remodeled and stiffened by collagen deposition and lysyl oxidase-mediated cross-linking (Finger et al., 2025). Matrix stiffening strengthens focal adhesion signaling and promotes tumor cell growth, invasion, dissemination and therapy resistance (Finger et al., 2025; Long et al., 2025)..

Cells convert mechanical cues into biochemical signals through mechanotransduction, in which cell–ECM adhesions are central (Long et al., 2025; Saraswathibhatla et al., 2023). Focal adhesions (FAs), the best-characterized cell-matrix adhesions, link F-actin to ECM ligands such as fibronectin and collagen via integrins (Kechagia al., 2019; Zuidema et al., 2020). Epithelial cells additionally form hemidesmosomes (HDs), a specialized adhesion structure (Molder et al., 2021; Walko et al., 2015). In type I HDs, integrin α6β4 binds laminin-332 in the basement membrane and connects to keratin intermediate filaments through plectin, BP180 and BP230, whereas type II HDs of epithelia contain integrin α6β4, plectin and keratin, but not BP180 or BP230 (Walko et al., 2015).

HDs also help regulate cellular tension. In keratinocytes and carcinoma cell lines, defective HDs, or disruption of the laminin–integrin α6β4–keratin linkage, promotes focal adhesion formation, spreading, traction forces and YAP activity (Wang et al., 2020). In MCF10A breast epithelial cells on laminin, β4 integrins couple the matrix to keratin filaments; the resulting keratin reinforcement reduces nuclear deformation by contractile forces and blunts YAP responses to substrate rigidity (Kechagia et al., 2023). Whether and how extracellular mechanical cues may regulate HDs is far less clear. A stiffer matrix alone was enough to make non-malignant MCF10A cells behave malignantly, whereas added basement-membrane ligand prevented this ((Chaudhuri et al., 2014). The authors suggested that stiffness hinders α6β4 from forming HDs.

In keratinocytes and squamous carcinoma cells, growth factors such as EGF trigger β4 phosphorylation by Fyn, PKC-α, ERK and RSK, which disassembles HDs (Frijns et al., 2012; Mariotti et al., 2001; Rabinovitz et al., 2004; te Molder & Sonnenberg, 2015). Conversely, calcineurin restrains β4 phosphorylation and promotes HD stability (Molder et al., 2021). Disassembly of HDs appears necessary for squamous carcinoma invasion, and β4 phosphorylation is elevated in invasive cutaneous SCC (Kashyap et al., 2011; Mariotti et al., 2001). In contrast, the Ca^2+^-dependent phosphatase calcineurin restrains β4 phosphorylation, at least in part indirectly, and stabilizes HDs (Kashyap & Rabinovitz, 2012; te Molder & Sonnenberg, 2015).

However, elevated integrin α6β4 expression is associated with more aggressive disease and worse prognosis in several carcinomas, including basal-like breast, pancreatic and head and neck squamous cancers (Stewart & O’Connor, 2015). But how these opposing observations relate remains unresolved. Also, whether and how mechanical cues such as matrix stiffness may regulate HDs, and how this may relate to the mechanoregulation of cancer cell malignancy, are not well understood.

Tensins are adhesion adaptor proteins that localize in focal adhesions through a shared C-terminal module; with Tensin-1 also found in fibrillar adhesions and Tensin-3 in clathrin-containing (reticular) adhesions (Liao & Lo, 2021; Lock et al., 2018; Zheng et al., 2025). Tensin-4 (TNS4), the smallest tensin family member, lacks the actin-binding region of TNS1–3 (Liao & Lo, 2021; Zheng et al., 2025). In epithelial cells, mechanical force recruits Tensin-4 to keratin fibers (Cheah et al., 2019). TNS4 was identified as a proximity interactor of integrin β4 in a BioID assay (te Molder et al., 2020). and suggested to co-precipitate and partially co-localize with integrin β4 at yet undefined adhesion sites of keratinocytes and to promote proliferation of keratinocytes and the progression of multiple carcinomas (Seo et al., 2017; Zheng et al., 2025).

We previously showed that matrix stiffness reprograms breast cancer cells at multiple levels. On reconstituted basement membrane-conjugated hydrogels, MCF10CA1a cells adopt an invasive morphology at breast cancer stiffness, with changes in mRNA (Göransson et al., 2023), protein synthesis (Göransson et al., 2025; Göransson & Strömblad, 2024) and kinase-activity (Yan et al., 2025). Here, we found that increased matrix stiffness elevates HD abundance in breast cancer cells and upregulates Tensin-4 protein, but not mRNA, across multiple breast cancer cell lines. At pathophysiological ECM stiffness, Tensin-4 localizes predominantly to HDs, where it is required for their maintenance, possibly through an interaction with calcineurin. Tensin-4 depletion disrupted HDs and the keratin network and suppressed the stiffness-induced malignant phenotype. These findings identify Tensin-4 as a matrix stiffness-regulated HD component that is required for HD integrity, the keratin network and stiffness-induced malignancy of breast cancer cells.

## Results

### High matrix stiffness and ligand density promote TNS4 protein expression in breast epithelial and cancer cells

We previously characterized the molecular alterations induced by ECM stiffening at the levels of mRNA, protein, and kinase activity (Göransson et al., 2023, 2025; Yan et al., 2025). When comparing CA1a cells grown on reconstituted basement membrane (rBM) cross-linked to hydrogels of high (5-8 kPa) versus low (400-500 Pa) matrix stiffness, resembling the stiffnesses of breast cancer and normal breast tissue, respectively, our mass spectrometry analysis identified 181 upregulated and 365 downregulated proteins (Göransson et al., 2025). Among these, we found Tensin-4 of particular interest and seek to validate this finding. Immunoblot analysis comparing CA1a cells grown on rBM at 0.5 kPa and 8 kPa revealed that matrix stiffness upregulated TNS4 protein levels in both untransformed human mammary epithelial cells (hTERT-HME1 and MCF10A) and human breast cancer lines (T-47D, CA1a, and HCC1143) (Fig. 1a). This stiffness-induced TNS4-increase occurred without corresponding changes in TNS4 mRNA levels (Fig. 1b), which is concordant with our previous RNA-seq data revealing no difference in TNS4 mRNA expression between these conditions (Göransson et al., 2023). This suggests post-transcriptional TNS4 regulation by the matrix stiffness. In addition, while HCC1143 cells stably expressing TNS4-EGFP exhibited higher baseline TNS4 protein and mRNA levels compared to parental or EGFP-expressing controls (Fig. 1c and SFig 1a-b), stiffness-dependent increases in TNS4 protein remained uncoupled from mRNA fluctuations across all HCC1143 variants (Fig. 1c-d). This supports the conclusion that mechanical cues regulate TNS4 expression specifically at the protein level, a mechanotransduction regulation level gaining increasing interest (Göransson & Strömblad, 2024).

**Figure 1.**
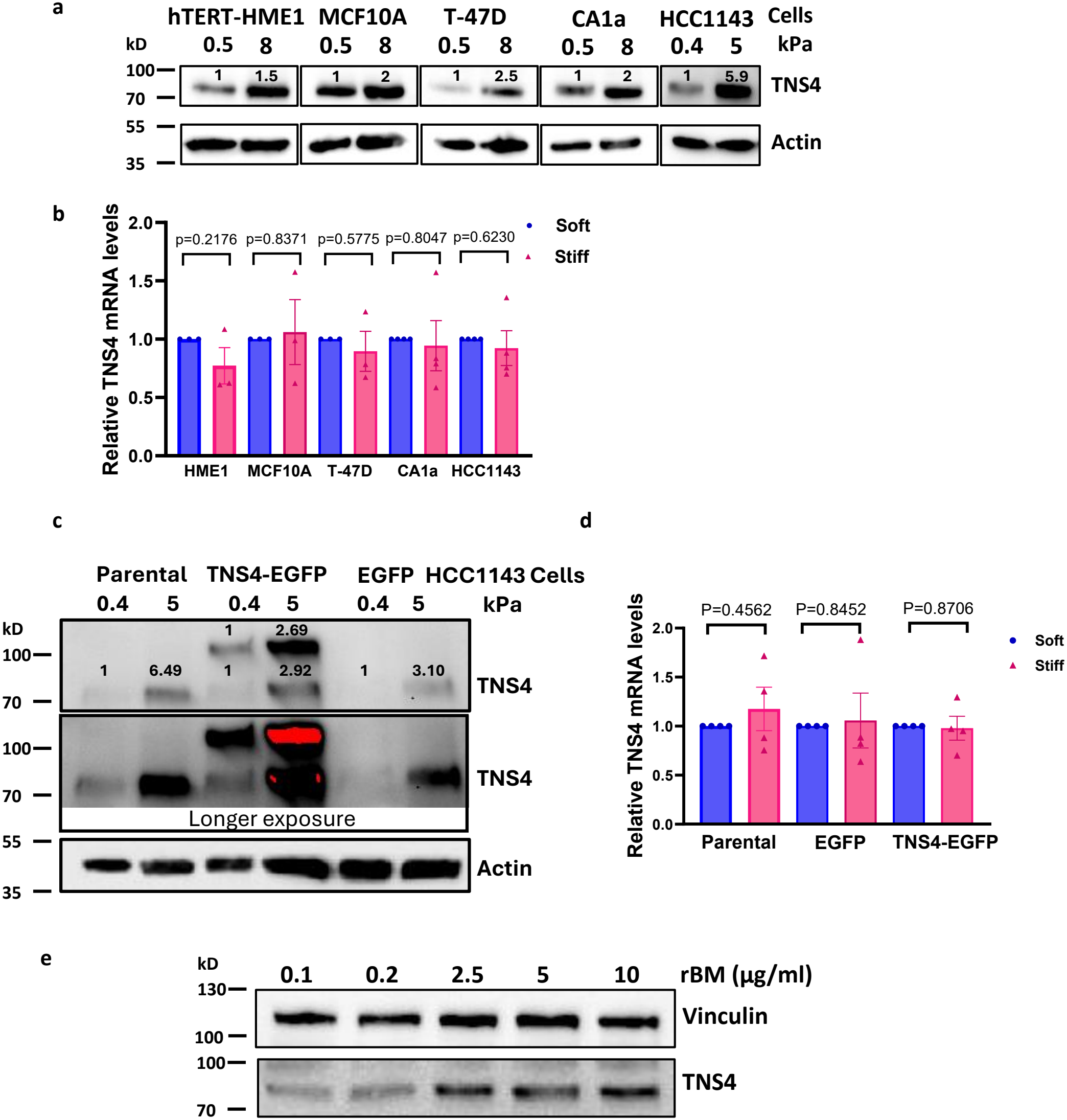
Matrix stiffness and ligand density promote Tensin-4 protein expression in breast epithelial and cancer cells. a, Immunoblot analysis of TNS4 and Actin (loading control) in untransformed human mammary epithelial cells (hTERT-HME1 and MCF10A) and human breast cancer cell lines (T-47D, CA1a, HCC1143) cultured on low (0.4-0.5 kPa) or high (5-8 kPa) stiffness for 3-5 days. Indicated relative TNS4 protein levels are normalized to loading control. **b,** Relative TNS4 mRNA levels in hTERT-HME1, MCF10A, T-47D, CA1a and HCC1143 Cells, normalized to actin (housekeeping gene) and expressed relative to average levels of low stiffness conditions. **c**, immunoblot of TNS4 and actin (loading control) in HCC1143 parental, EGFP-OE, and TNS4-EGFP-OE cells grown on rBM at low (0.4 kPa) or high (5 kPa) stiffness hydrogels for 4 days. Indicated relative TNS4 protein levels are normalized to loading control. **d**, Relative TNS4 mRNA levels in HCC1143 parental, EGFP-OE, and TNS4-EGFP-OE cells across hydrogel stiffness conditions grown as in (**c**), normalization and analysis as in (**b**). e, Representative immunoblot of TNS4 and vinculin (loading control) of CA1a cells cultured on suspension dishes with increasing rBM ligand concentrations for 2 days. **b and d**, Bars represent mean ± SEM from three or more independent experiments, each with technical duplicates, and p-values determined by unpaired t-test.

Because integrin clustering and signaling are modulated by ECM ligand density (Ross et al., 2013), we analyzed whether ECM ligand concentration may influence TNS4 protein. Culturing CA1a cells on increasing concentrations of rBM ligand resulted in a dose-dependent upregulation of TNS4 protein (Fig. 1e). Together, these findings demonstrate that both increased matrix stiffness and ligand density promote TNS4 protein expression.

### TNS4 depletion reverses the matrix stiffness induced breast cancer cell malignant phenotype

To test the potential function of TNS4 in the stiffness-induced invasive and proliferative phenotype occurring in Ca1a cells at 5-8 kPa, but not at 400-500 Pa (Göransson et al., 2025), we knocked-down TNS4 in Ca1a and HCC1143 human breast cancer cells and grew these cells on rBM at 5 kPa (Fig 2 a-g). TNS4 knock-down inhibited the invasive phenotype, as well as cell proliferation (Fig 2c-g). Consistently, overexpression of TNS4-EGFP in HCC1143 cells partially rescued the proliferation defect caused by TNS4 knock-down (Fig. 2h-j). This indicates that the TNS4 upregulation by stiff matrix in part is critical for the stiffness-driven invasive and proliferative breast cancer cell phenotype.

**Figure 2.**
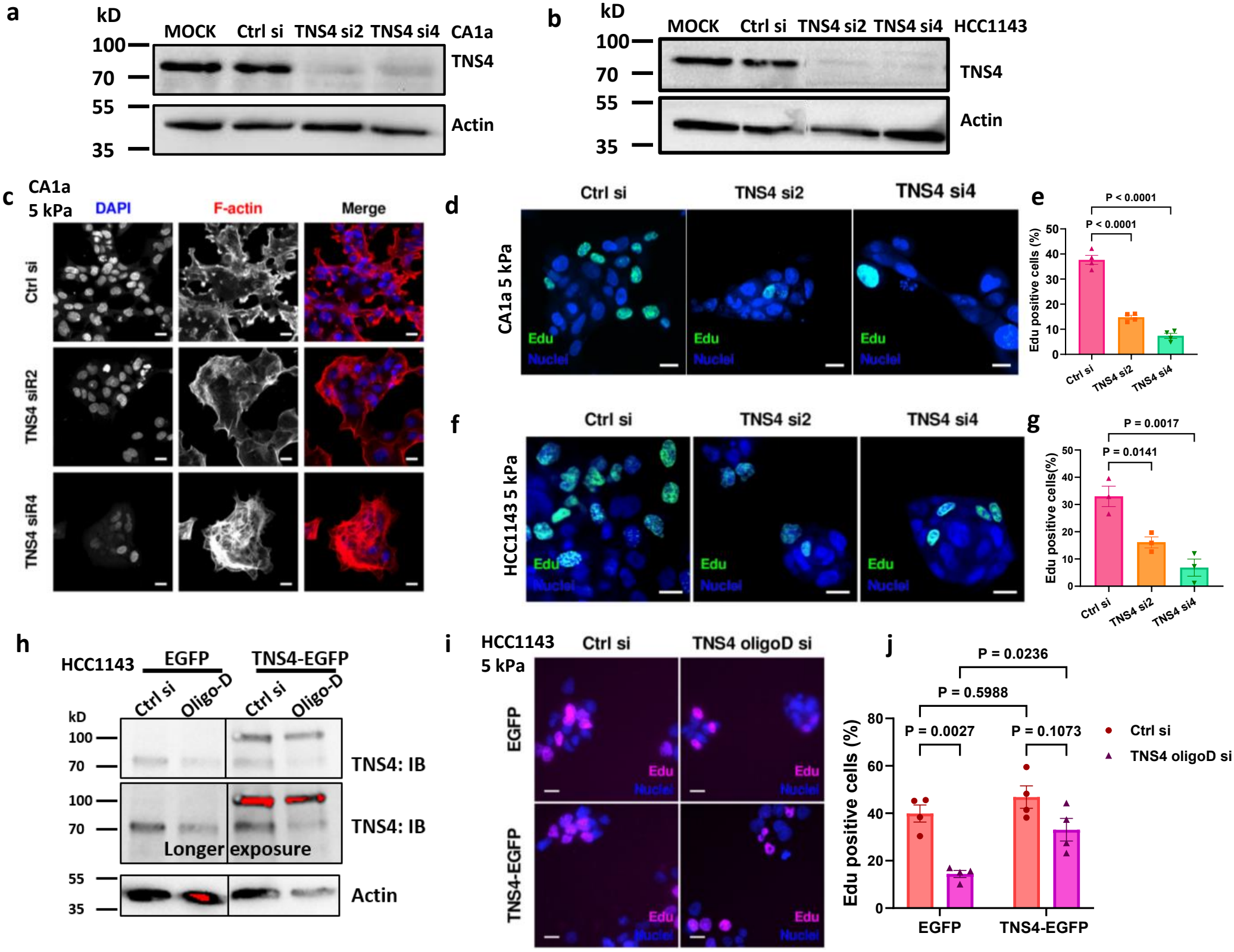
TNS4 depletion reverses the matrix stiffness induced breast cancer cell malignant phenotype. **a** and **b,** Representative immunoblot of TNS4, and Actin (loading control) in CA1a **(a**) and HCC1143 **(b)** cells treated with control or TNS4 siRNAs for 3 days. **c,** Representative single-plane confocal images sections of the cell-ECM interface of CA1a cells transfected with control siRNA or TNS4 siRNAs for 4 days with nuclei (blue) and F-actin (red) staining. **d-g,** Representative images of Edu (green) labeling in CA1a (**d**) and HCC1143 (**f**) cells transfected with control siRNA or TNS4 siRNAs for 4 days, and quantification of Edu positive cells in CA1a cells (**e**) and HCC1143 cells (**g**). Bars display mean ± S.E.M., with p-values determined by one-way ANOVA and Dunnett’s multiple comparisons test. **h,** Immunoblot of TNS4 and Actin (loading control) in EGFP- or TNS4-EGFP expressing HCC1143 cells treated with control siRNA or TNS4 oligo-D siRNA to which the TNS4-EGFP is resistant. **i-j,** EGFP- or TNS4-EGFP-expressing HCC1143 cells transfected with control siRNA or TNS4 oligo-D siRNA for 4 days. **i,** images of cells immuno-labeled for Edu (magenta) and **j,** quantification of Edu-positive cells. Bars show mean ± S.E.M., with p-values determined by 2-way ANOVA and Tukey’s multiple comparisons test. Data in **e, g,** and **j** are derived from three or more independent biological experiments. Scale bars, 20 µm.

### TNS4 predominantly localizes to hemidesmosomes at a stiffness resembling breast cancer

To investigate how TNS4 might control the stiffness-induced breast cancer phenotype, and given that TNS4 can occur in cell-matrix adhesions (Katz et al., 2007; Muharram et al., 2014; Zheng et al., 2025), we examined the possible TNS4 location in CA1a and HCC1143 in different cell-matrix adhesion structures by co-labeling for markers of different adhesion types (Fig 3-4).

**Figure 3.**
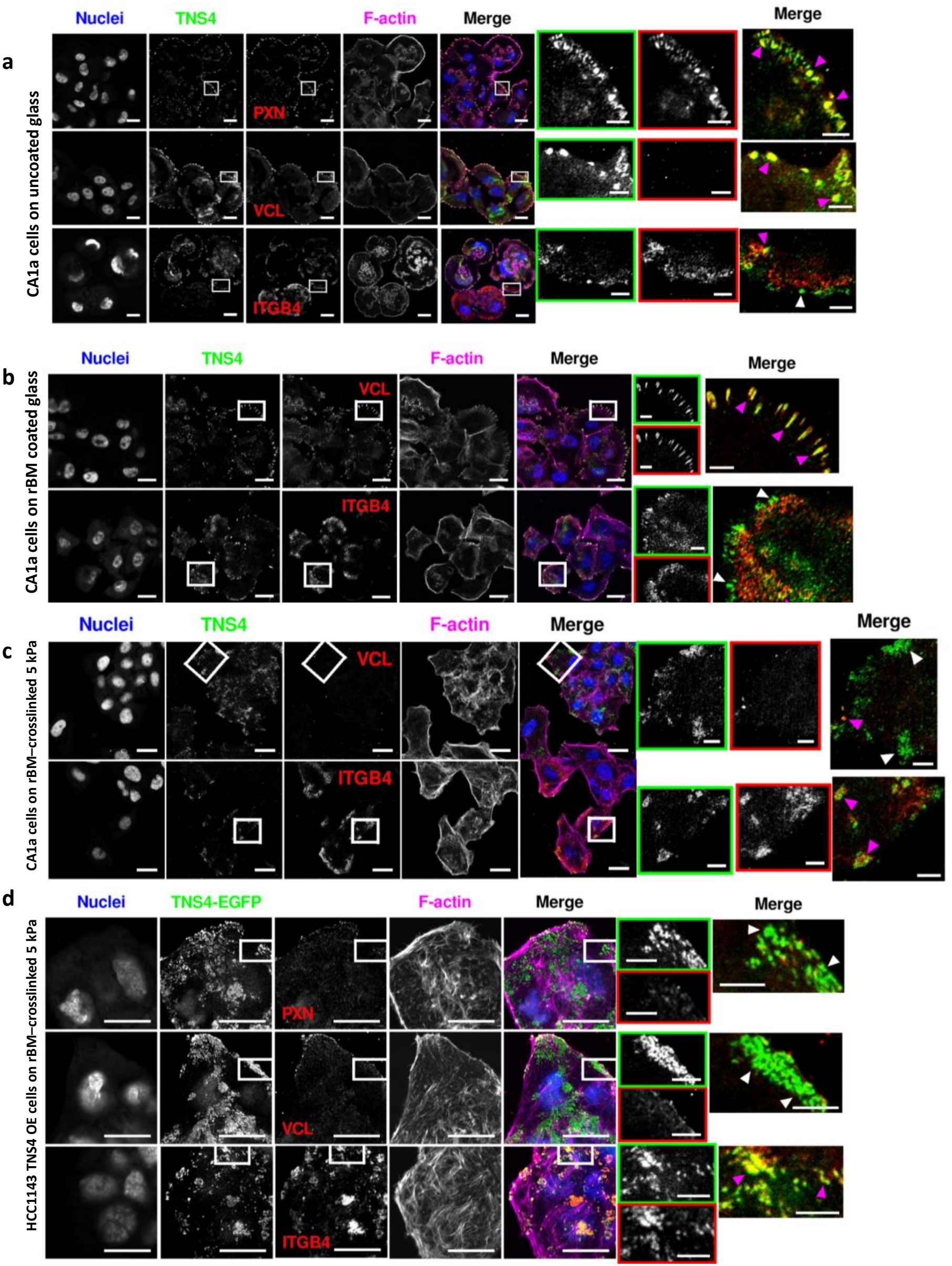
Tensin-4 co-localizes with integrin β4 at pathophysiological matrix stiffness. a, Representative confocal images of CA1a cells cultured on glass-bottom plates for 3 days, showing nuclei (blue), F-actin (magenta), and immunolabeling for TNS4 (green) together with paxillin (red, top), vinculin (red, middle), or integrin β4 (red, bottom). **b,** Confocal images of CA1a cells cultured for 3 days on glass-bottom plates coated with 0.14 mg/ml rBM, stained for nuclei (blue), F-actin (magenta), and immunolabelled against TNS4 (green), vinculin (red, top) or integrin β4 (red, bottom). **c,** Representative images illustrating Nuclei (blue) and F-actin (magenta) staining as well as immuno-labelling for TNS4 (green), vinculin (red, top) or integrin β4 (red, bottom) of CA1a cells cultured on rBM-cross-linked 5 kPa hydrogels for 3 days. **d,** Confocal images of TNS4-EGFP–expressing HCC1143 cells cultured on rBM-cross-linked 5 kPa hydrogels for 2 days, immunolabeled for paxillin (red, top), vinculin (red, middle), or integrin β4 (red, bottom) with nuclei (blue) and F-actin (magenta) staining. Hydrogels used in **c,** and **d** were cross-linked with 0.14 mg/ml rBM. All images in Fig. 3 are representative of three or more independent biological experiments. Magenta and white arrowheads in the magnified regions of a-d denote representative sites of signal overlap and lack of signal overlap, respectively. Scale bars, 20 µm (main images) and 5 µm (magnified regions).

**Figure 4.**
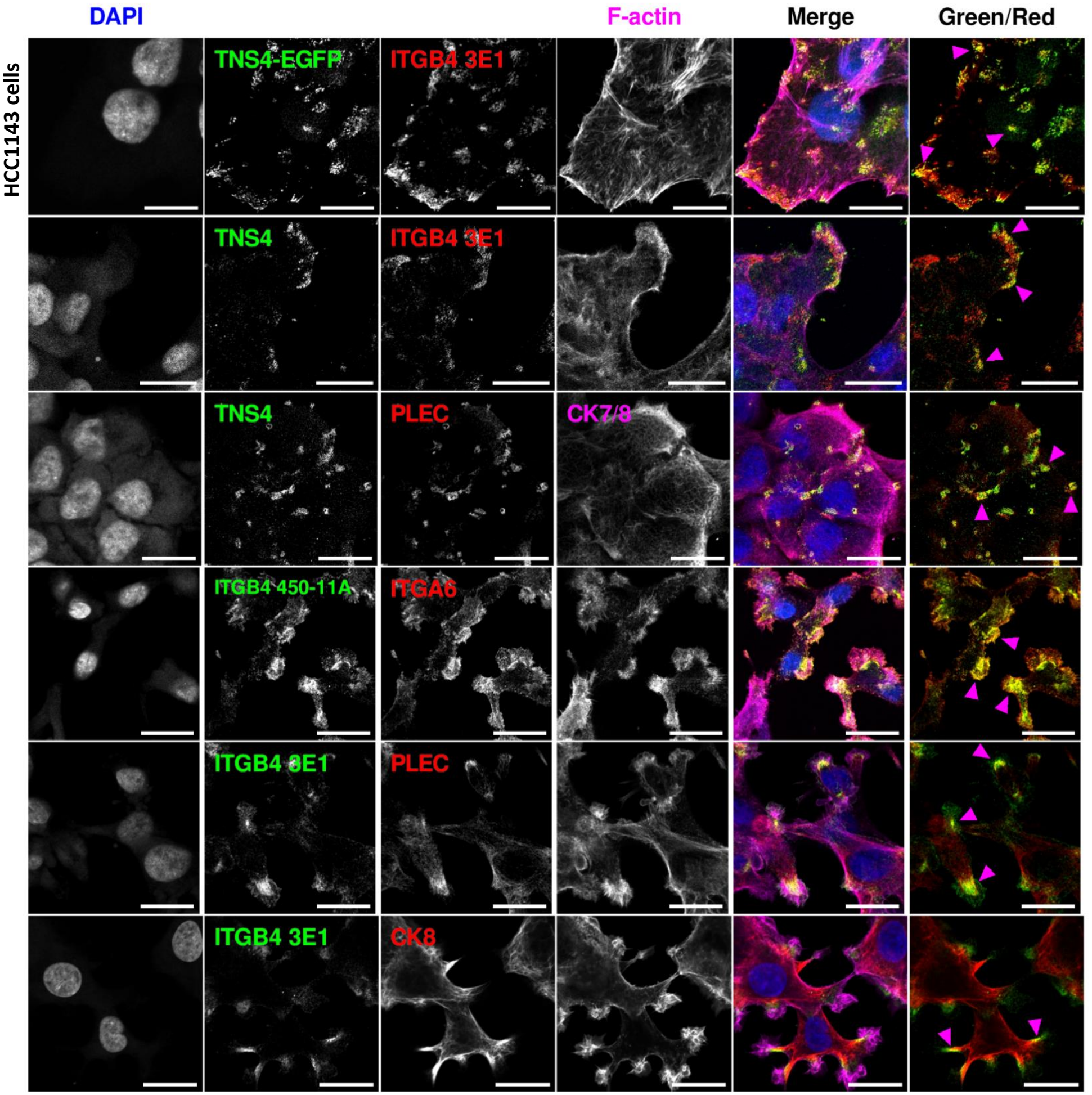
Tensin-4 localization at hemidesmosomes at patho-physiological matrix stiffness. Representative confocal microscopy images of HCC1143 TNS4-EGFP-overexpressing cells (top) or CA1a cells cultured on 5 kPa hydrogels for 3 days. Cells were immuno-labelled for TNS4 and the indicated hemidesmosome-associated markers: integrin β4 (antibodies 3E1 or 450-11A), plectin, integrin α6, keratin 8, and keratin 7/8. Nuclei were stained with DAPI (blue), and F-actin was stained with phalloidin (magenta). Magenta and white arrowheads in the merged images indicate sites of colocalization and absence of colocalization, respectively. Hydrogels used in Fig. 4 were cross-linked with 0.14 mg/ml rBM. All images in Fig. 4 are representative of at least three independent biological experiments. Scale bars, 20 µm.

In CA1a cells cultured on glass without coating, TNS4 strongly colocalized with the paxillin and vinculin markers of focal adhesions but showed minimal colocalization with β4 integrin (Fig. 3a). rBM matrix such as Matrigel and Cultrex used in this study are primarily composed of laminin, collagen IV, and entactin. Epithelial cell adhesion to these matrix components are mainly mediated by β1 and β4 integrins (Hynes, 2002). When CA1a cells were grown on glass coated with rBM, TNS4 was mainly localized at FAs and also showed minor colocalization with integrin β4 by mab 3E1 (Fig. 3b). We then examined TNS4 localization in breast cancer cells cultured on rBM-coated hydrogels with stiffness mimicking breast cancer. Interestingly, at 5 kPa rBM, TNS4 was highly enriched at integrin β4-positive adhesions, whereas we detected few vinculin-containing FAs and minimal colocalization of TNS4 with vinculin (Fig. 3c). The same TNS4 localization pattern was also seen in HCC1143 TNS4-EGFP expressing cells cultured on 5 kPa, despite differences in integrin β4-adhesion morphology between CA1a and HCC1143 cells (Fig. 3d, Fig 4). At 5 kPa rBM, TNS4 also co-localized with integrin β4 labelled by the mab 3E1, and also with plectin, and keratin-8, and integrin β4 mab 450-11A co-labelled adhesions with anti-integrin α6 (Fig 4). The presence of integrin β4, integrin α6, plectin, and keratin in these adhesions indicate that they are hemidesmosomes (HDs). Overall, these findings indicate that TNS4 in breast cancer cells primarily localizes at HDs in cells grown at stiffness levels characteristic of breast cancer.

### Hemidesmosomes are controlled by the matrix stiffness

The localization at HDs of the stiffness-upregulated TNS4 at the 5 kPa resembling breast cancer stiffness prompted us to examine if these HDs may be controlled by the matrix stiffness. Indeed, an increased matrix rigidity, from normal breast-like 400 Pa to breast cancer-like 5 kPa, promotes integrin α6 and β4 double positive adhesions in CA1a cells (Fig. 5a-c). Given that these adhesions also co-labelled with integrin β4, plectin and keratin-8 (Fig 4), this indicates that increased matrix stiffness, mimicking the matrix stiffening in breast cancer, promotes HD abundance.

**Figure 5.**
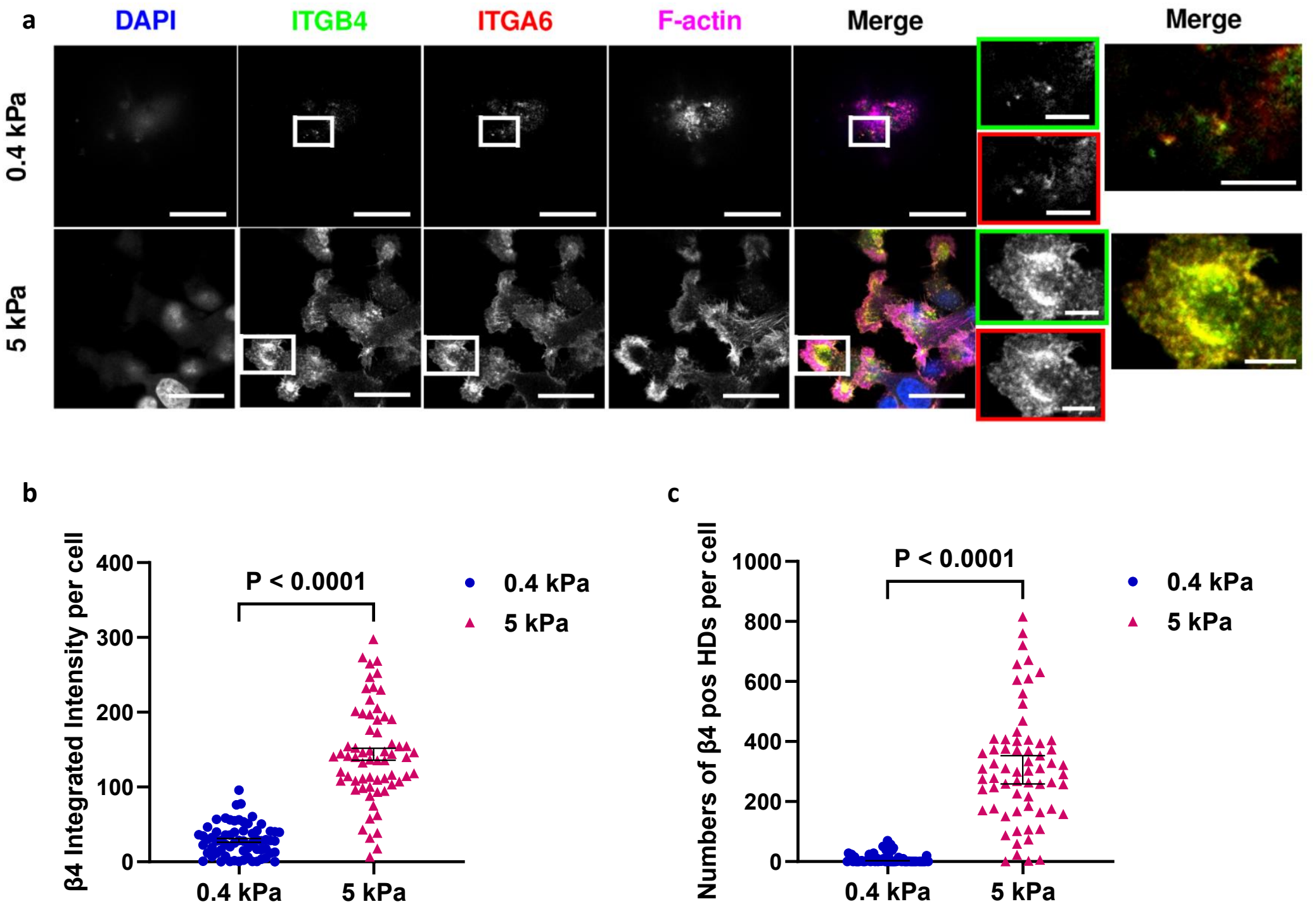
Hemidesmosomes are controlled by the matrix stiffness. a, Confocal images of immune-fluorescently labelled integrin β4 (green) and integrin α6 (red) of CA1a cells grown on rBM cross-linked onto 0.4 kPa or 5 kPa hydrogels for 3 days, along with nuclei (blue) and F-actin (magenta) stainings. **b** and **c,** Quantification of integrated intensity of integrin β4 **(b)** or numbers of β4 positive hemidesmosomes **(c)** per cell in CA1a cells. Bars show median ± quartiles, with p-values determined by Mann-Whitney test. Hydrogels used in Fig. 5 were cross-linked with 0.14 mg/ml rBM. Data in **b,** and **c** are derived from three or more independent biological experiments. Scale bars, 20 µm (main images) and 5 µm (magnified regions).

### Tensin-4 is essential for maintaining hemidesmosome integrity in human breast cancer cells

Both CA1a and HCC1143 human breast cancer cells primarily form HDs when cultured on 5 kPa hydrogels coated with rBM (Fig. 3-5). Importantly, TNS4 siRNA knock-down by two distinct siRNAs inhibits HDs in both CA1a and HCC1143 cells cultured on 5 kPa hydrogels (Fig. 6a-d). Consistently, overexpression of siRNA-resistant TNS4-EGFP rescued integrin β4 intensity and HD formation in HCC1143 cells following siRNA knock-down of the endogenous TNS4 (Fig. 6e-f). However, TNS4 overexpression on top of endogenous TNS4 was not sufficient to further increase HD abundance (SFig 2a-b). To identify potential TNS4-interacting proteins that may be involved in control of HDs, we performed GFP-trap affinity purification of wild-type TNS4-EGFP from HCC1433 cells stably expressing TNS4-EGFP, followed by mass spectrometry analysis of the co-purified proteins (Supplementary table 1). Although TNS4 has previously been reported to co-precipitate with integrin β4 (Seo et al., 2017), our mass spectrometry analysis did not identify integrin β4 among the proteins co-precipitated with TNS4-EGFP (Supplementary Table 1). However, interestingly, we found multiple isoforms of calcineurin, a known promotor of integrin β4-mediated HDs (Supplementary Table 1). We validated the TNS4-calcineurin interaction by immunoprecipitation followed by immunoblotting (Fig 6g). These findings suggest that stiffness-upregulation of TNS4 contributes to promotion of HD formation by increased ECM-stiffness, possibly through TNS4-mediated localization of calcineurin to HDs.

**Figure 6.**
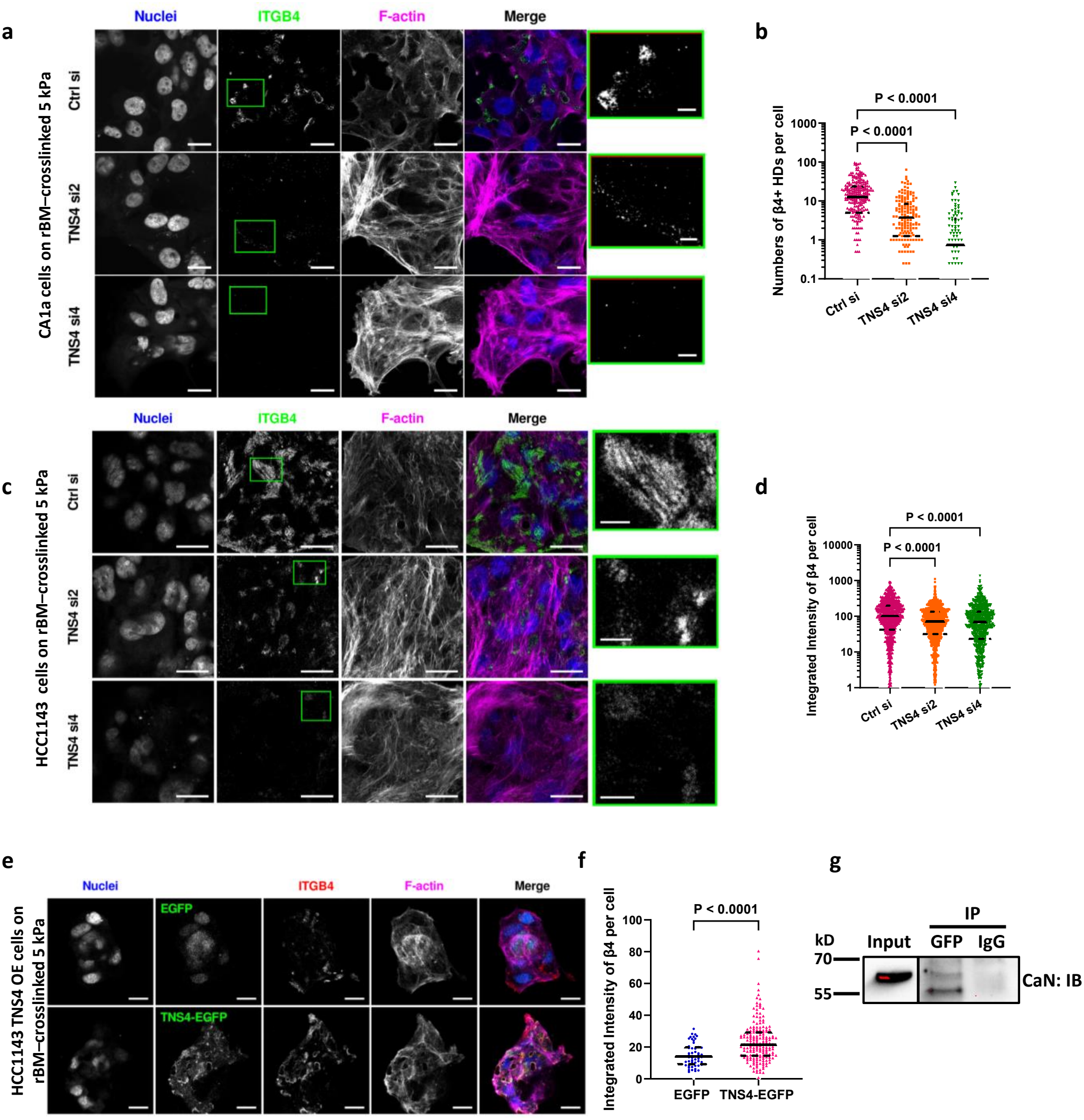
TNS4 is essential for hemidesmosome maintenance in human breast cancer cells at patho-physiological stiffness. a,c, Representative images of immunolabeling for integrin β4 (green), and staining of nuclei (blue) and F-actin (magenta) in **a)** CA1a and **c)** HC1433 cells treated with control siRNA or TNS4 siRNAs on 5 kPa hydrogels for 4 days post-transfection. **b,d,** Quantification of numbers of integrin β4-positive hemidesmosomes per cell in **b)** CA1a and **d)** HCC1143 cells. Bars show median ± quartiles, with p-values determined by Kruskal-Wallis test and Dunn’s multiple comparisons test. The Y-axes are plotted on a log10 scale. **e,** Confocal images of HCC1143 cells expressing EGFP (top) or TNS4-EGFP (bottom) and treated with TNS4 oligo-D siRNA to which TNS4-EGFP is resistant, cultured on 5 kPa hydrogels for 4 days post-transfection. Cells were immunolabeled for integrin β4 (red), and stained for nuclei (blue), and F-actin (magenta). **f,** Quantification of integrated intensity of integrin β4 per cell in HCC1143 overexpressing cells subject to oligo-D siRNA. Bars show median ± quartiles, with p-values determined by Mann-Whitney test. **g,** Immunoprecipitation of TNS4-EGFP followed by immunoblotting using an anti-pan-calcineurin A antibody. Hydrogels used in Fig. 6 were coated with 0.14 mg/ml rBM. Data in **b, d,** and **f** are derived from three or more independent biological experiments. Scale bars, 20 µm (main images) and 5 µm (magnified regions).

### Tensin-4 N-terminal is critical for hemidesmosome localization in human breast cancer cells

A previous study suggested that the SH2-domain located in the TNS4 C-terminal half is critical for its localization to focal adhesions of hepatocellular carcinoma cells (Chan et al., 2015). To examine what parts of TNS4 may be critical for its localization to focal adhesions and HDs of breast cancer cells, we stably expressed wt TNS4-EGFP and TNS4-EGFP fragments in HCC1433 breast cancer cells (Fig 7). As shown in Fig 7b-c, wt TNS4, as well as the TNS4-N-terminus (aa 1-223) and the TNS4 lacking its PTB domain (ΔPTB) partially co-localized with the focal adhesion markers vinculin (Fig 7a) and the HD-associated marker integrin β4 (Fig 7c) on rBM-coated glass. Furthermore, the TNS4-C-terminus (aa 233-715) showed partial co-localization with vinculin (Fig 7a), but no apparant co-localization with integrin β4 (Fig 7c), while the TNS4-PTB domain did not colocalize with any of these markers (Fig7b-c). Importantly, as shown in Fig 7d, on rBM at the 5 kPa breast cancer-resembling stiffness, wt TNS4, the TNS4-N-terminus, and TNS4 lacking its PTB domain (ΔPTB) co-localized to a high degree with integrin β4, while the TNS4 C-terminus or PTB-domain did not display any such co-localization. These findings suggest that the TNS4 N-terminus is essential for the localization of TNS4 to β4-containing adhesion structures.

**Figure 7.**
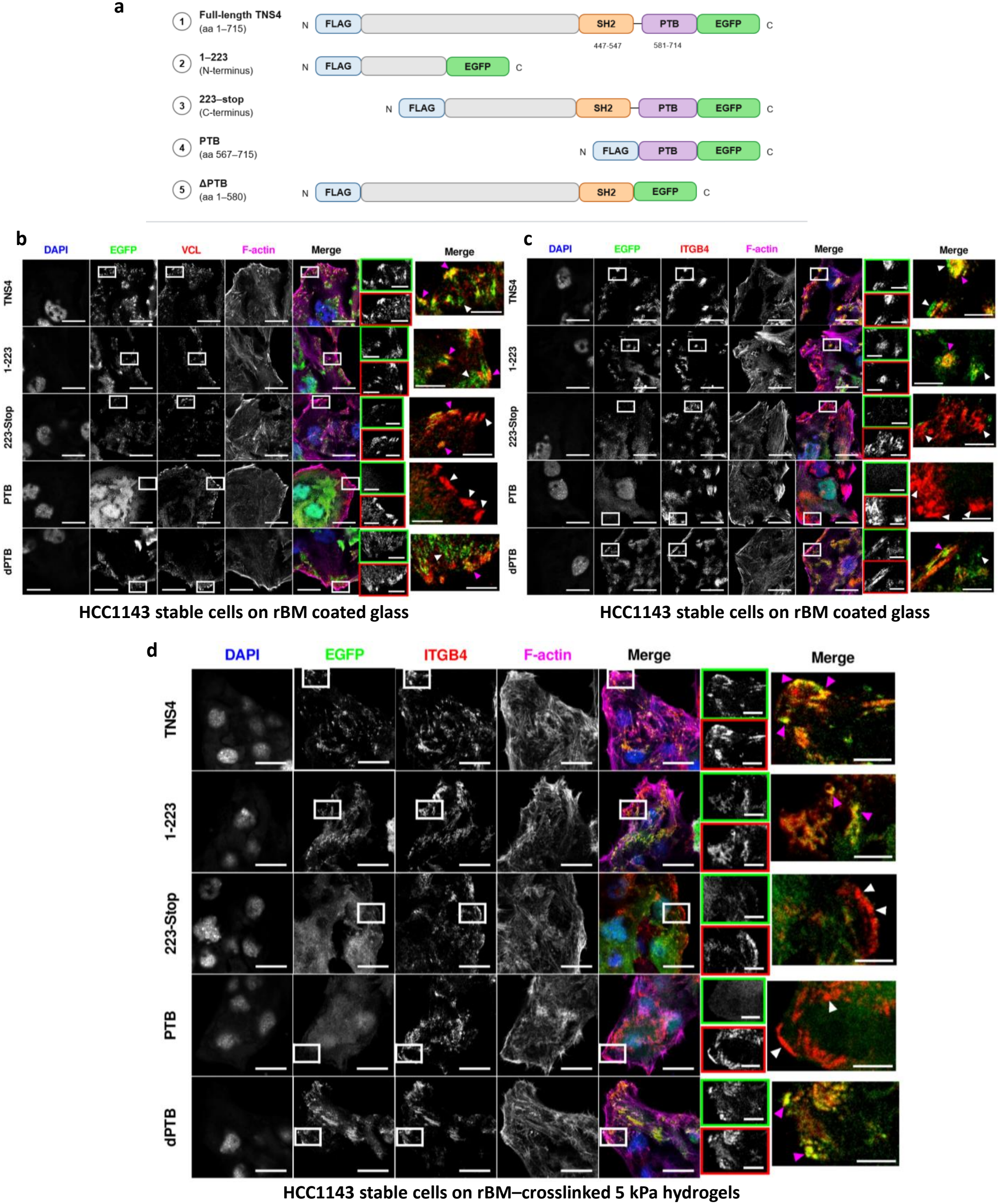
Tensin-4 N-terminal is critical for localization at hemidesmosomes in human breast cancer cells at patho-physiological stiffness. a, Schematic representation of the TNS4-EGFP expression constructs used in Fig. 7 and their domain composition. b and c, Confocal images of immune-fluorescently labelled vinculin (red) (b) or integrin β4 (red) (c), for HCC1143 TNS4-EGFP-OE, 1-223-EGFP-OE, 223-Stop-EGFP-OE, PTB-EGFP-OE, dPTB-EGFP-OE cells on rBM coated glass for 3 days, along with nuclei (blue) and F-actin (red) staining. **d,** Representative images of HCC1143 TNS4-EGFP-OE, 1-223-EGFP-OE, 223-Stop-EGFP-OE, PTB-EGFP-OE, dPTB-EGFP-OE cells showing labeling for integrin β4 (red), nuclei (blue), and F-actin (magenta) on rBM–crosslinked 5 kPa hydrogels. Magenta and white arrowheads in the magnified regions denote representative sites of signal overlap and lack of signal overlap, respectively. Scale bars, 20 µm (main images) and 5 µm (magnified regions).

### Tensin-4 maintains keratin and F-actin organization in breast cancer cells at pathophysiological matrix stiffness

Given that HDs link the keratin filaments to the basement membrane, we examined how the matrix stiffness may affect the keratin filaments in CA1a cells cultured on hydrogels of varying stiffness. On 5 kPa (stiff) matrix, CA1a cells exhibited larger spreading areas and a well-organized keratin network extending throughout the cytoplasm, compared to the more peripheral and differently organized keratin observed on 0.4 kPa (soft) matrix (Fig. 8a-b). Given the critical role of TNS4 in HD formation, we next assessed its potential involvement in keratin network organization. siRNA-mediated knockdown of TNS4 in CA1a cells cultured on stiff (5 kPa) rBM led to reduced cell spreading and disrupted keratin organization, resembling the keratin distribution seen in cells cultured on soft (0.4 kPa) rBM, where keratin was predominantly enriched at the cell periphery (Fig. 8c-d). Notably, TNS4 depletion also dramatically increased actin stress fiber formation, indicating heightened intracellular mechanotransduction and contractility (Fig. 8d). Consistently, TNS4 knockdown in CA1a cells significantly increased phospho-myosin light chain 2 (pMLC, Ser19), a marker of Myosin II activation (Matsumura et al., 1998) (Fig. 8e-f), as well as focal adhesions abundance (Fig 8 g-h). Furthermore, TNS4-siRNA led to increased nuclear size and reduced nuclei circularity in Ca1a cells (Fig 8 i-l). Together, these results demonstrate that TNS4 is essential for maintaining keratin and F-actin organization in breast cancer cells at physiological stiffness, as well as for the preservation of the nuclear morphology.

**Figure 8.**
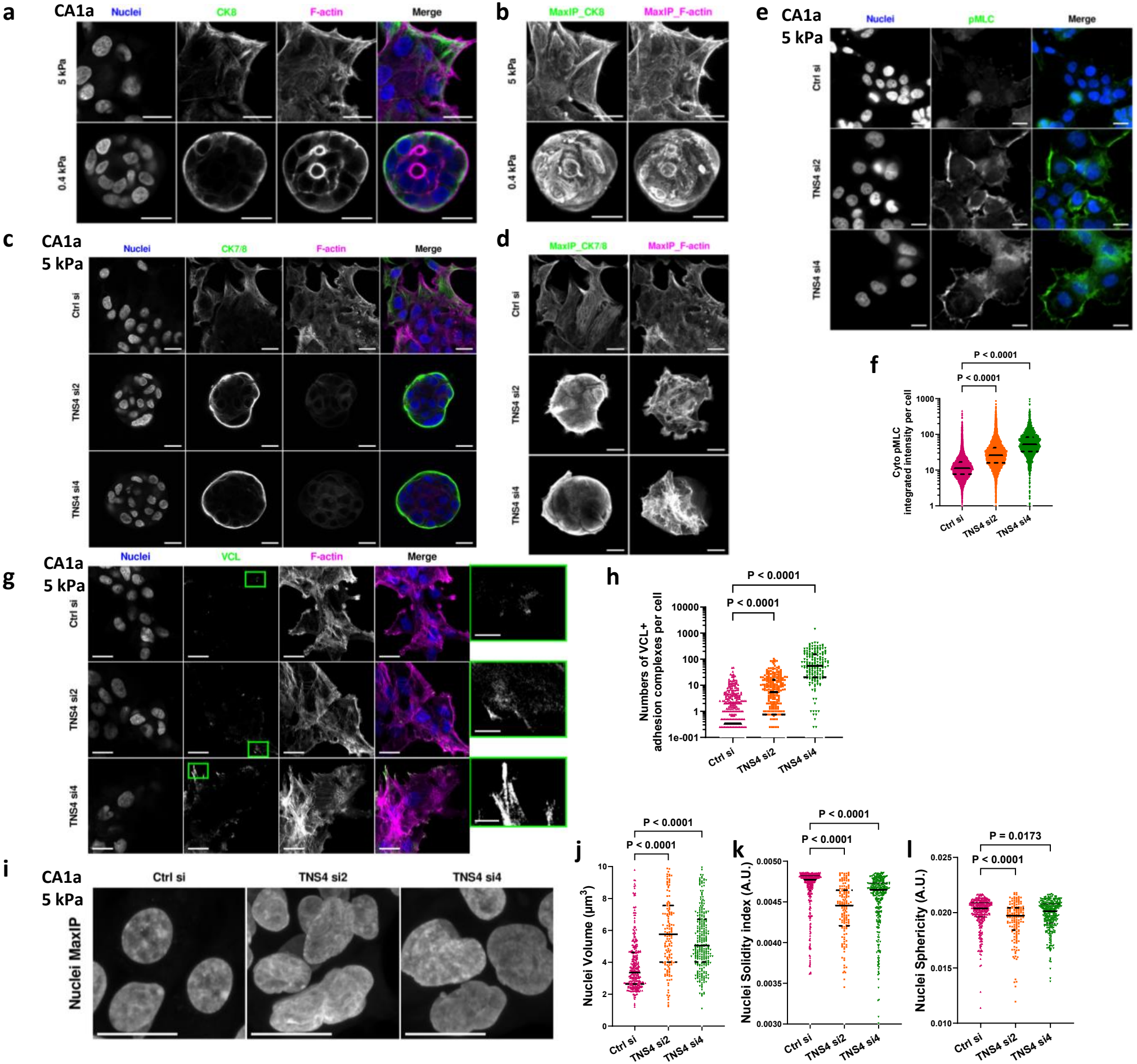
Tensin-4 maintains keratin and F-actin organization at patho-physiological matrix stiffness. a, Representative single-plane confocal images of CA1a cells cultured for 4 days on 5 kPa or 0.4 kPa hydrogels, immunolabeled for CK8 (green), F-actin (magenta), and nuclei (blue) using Z-stack imaging and **b,** Maximum intensity projection (MaxIP) images of CK8 (green) and F-actin (magenta) derived from the Z-stacks shown in **a**. **c,** Single-plane confocal images of CA1a cells transfected with control or TNS4 siRNAs for 4 days, immunolabeled for CK7/8 (green), and F-actin (magenta). The confocal sections were selected to optimally project the keratin network. **d,** Maximum intensity projection (MaxIP) images of CK7/8 (green), and F-actin (magenta) from the Z-stacks shown in **c**. **e,** Spinning disk confocal images of CA1a cells showing labeling for pMLC (green), and nuclei (blue) after transfected with control or TNS4 siRNAs for 4 days. **f,** Quantification of integrated intensity of cyto pMLC in CA1a cells. Bars show median ± quartiles, with p-values determined by Kruskal-Wallis test and Dunn’s multiple comparisons test. Y-axis is plotted on a log10 scale. **g,** Vinculin (green) immuno-labeling in CA1a cells transfected with control siRNA or TNS4 siRNAs for 4 days and imaged via confocal microscope with nuclei (blue) and F-actin (magenta) staining. **h,** Quantification of vinculin positive adhesion complex numbers per cell in transfected CA1a cells. Bars show median ± quartiles, with p-values determined by Kruskal-Wallis test and Dunn’s multiple comparisons test. Y-axis is plotted on a log10 scale. **i,** Maximum intensity projection (MaxIP) images of nuclei acquired from Z-stack imaging in CA1a cells treated with control siRNA or TNS4 siRNAs for 4 days. **j-l,** Quantification of nuclei volume **(j),** solidity index **(k)**, and sphericity **(l)** in CA1a cells. Bars show median ± quartiles, with p-values determined by Kruskal-Wallis test and Dunn’s multiple comparisons test. All images in Fig. 8 are representative of at least three independent biological experiments. Scale bars, 20 µm (main images) and 5 µm (magnified regions).

### Keratin network disruption promotes contractility and suppresses proliferation in breast cancer cells

We next asked how direct disruption of the keratin filaments may affect F-actin organization. For this purpose, we used Withaferin A (WFA), a natural compound that disrupts intermediate filament networks of keratin and vimentin (Grin et al., 2012). Given that all CA1a cells express keratin, wheras only approximately 6% of the CA1a cells express vimentin (Supplementary Fig 3a), the effects of WFA on the intermediate filament network in this context can be attributed primarily to keratin disruption. WFA treatment caused the collapse of keratin filaments into dense, perinuclear aggregates and increased pMLC levels and focal adhesion abundance in the CA1a cells, recapitulating the phenotype observed upon TNS4 depletion (SFig.3 b-f). The keratin filaments can protect the nucleus from actomyosin-mediated mechanical deformation (Kechagia et al., 2023). In line with this, keratin disruption resulted in larger, more wrinkled, and less spherical nuclei (SFig. 4g). Taken together with the similar nuclear phenotype caused by TNS4-siRNA, this suggests that the TNS4-HD–keratin network shields the nucleus from stretch by actomyosin contractility.

Similarly, WFA treatment also inhibited cell proliferation in CA1a cells (SFig. 3h-i). Together, these findings suggest that depletion of TNS4 or disruption of the keratin cytoskeleton induces similar cellular phenotypes, ultimately leading to reduced cell proliferation. Given that TNS4-knock-down led to disruption of the keratin network, this indicates a TNS4–HD-keratin axis in the mechanotransduction controlling breast cancer cell growth.

## Discussion

Here we identify matrix stiffness as a regulator of HDs in breast cancer cells, and TNS4 as a stiffness-regulated component with a key function in sustaining HD integrity, the keratin network and the stiffness-induced malignant phenotype.

While intracellular factors such as keratin and ROCK activity have been linked to HD formation (Fujiwara et al., 2018), how extracellular mechanical cues regulate HDs has remained poorly understood. This prompted us to examine HDs in breast cancer cells on matrices of defined stiffness. HD abundance was higher at 5 kPa, resembling breast cancer tissue, than at 400 Pa, resembling normal breast, whereas HDs were rare on glass, a substrate of non-physiological rigidity. In parallel, TNS4 protein was upregulated at 5 kPa as compared to 400 Pa across several breast cancer cell lines, and TNS4 localized predominantly at HDs at this stiffness. While an indirect gene regulatory connection between TNS4 and β4 integrin has been proposed (Liao & Lo, 2021), and TNS4 co-localization with integrin β4 been observed in keratinocytes (Seo et al., 2017), TNS4 has not been recognized as an HD component. Importantly, TNS4 was required for HD maintenance. However, whether TNS4 supports HD assembly, prevents disassembly, or both, remains to be determined. On glass, TNS4 instead localized at focal adhesions, even though both surfaces carried the same reconstituted basement membrane coating, in agreement with its previous description as an FA protein (Katz et al., 2007; Muharram et al., 2014; Zheng et al., 2025). This raises the possibility that TNS4 redistributes between focal adhesions and integrin β4-containing adhesions depending on matrix rigidity. Although we have not been able to determine if the integrin β4-positive adhesions contain electron-rich plaques characteristic of HDs, the co-localization of integrin β4, integrin α6, and plectin, with an enrichment of keratin; the visible link to keratin fibers; as well as the loss of the keratin fiber structure upon TNS4-depletion-mediated disruption of these adhesions, suggest that these adhesions are HDs (Molder et al., 2021; Walko et al., 2015). However, further investigation is needed to firmly establish whether TNS4 constitutes an integral part of HDs and if so how it may connect to other HD components.

Disruption of the keratin network by TNS4 depletion led to increased FA formation and stress fiber assembly in line with the reinforced FA-based force generation after loss of integrin α6β4 (Wang et al., 2020), which links the keratin filaments to the plasma membrane through plectin at HDs (Molder et al., 2021; Walko et al., 2015). While most studies investigating integrin-mediated cellular responses to increased ECM stiffness and mechanotransduction have focused on components such as fibronectin and collagen (Kechagia et al., 2019), laminin plays a distinct regulatory role (Kechagia et al., 2023). Specifically, laminin can alter rigidity-driven mechanotransduction, as the pronounced FA growth and stress fiber formation typically observed on fibronectin or collagen substrates was inhibited on laminin (Kechagia et al., 2019; Kechagia et al., 2023). Our data may therefore imply that the HD–keratin axis may serve as a homeostatic mechanism in breast cancer cells, counterbalancing the F-actin cytoskeleton. Disruption of this axis disturbs the equilibrium between keratin and F-actin networks, likely resulting in heightened cellular contractility, which is consistent with the mechanical protection provided by intermediate filaments in mammary epithelial cells (Kechagia et al., 2023)(Kechagia et al., 2023). Intermediate filaments also buffer the nucleus against deformation and contributes to preservation of the genomic integrity (Kechagia et al., 2023; Laly et al., 2021; Patteson et al., 2019). Beyond that, our findings identify a critical function for TNS4 in keratin filament-mediated mechanical protection of the nucleus, with loss of TNS4 potentially sensitizing cells to mechanical stress and contributing to impaired cell growth. This may explain why TNS4 is frequently overexpressed in various solid tumors and implicated in tumor progression, metastasis and therapy resistance (Katz et al., 2007; Lo, 2014; Y. Wang et al., 2024; Zhao et al., 2024).

HDs and their constituents have diverse and complex roles in cancer, with reports suggesting that they can both suppress and promote aggressive behavior. Differences in cell types, in 2D versus 3D culture and in ligand supply may contribute to the observed differences. On the one hand, progression from carcinoma *in situ* to invasive breast cancer coincides with loss or aberrant expression of HD proteins, and invasive cells typically lack HDs (Bergstraesser et al., 1995). In line with this, dismantling of HDs through integrin β4 phosphorylation accompanies migration and invasion in squamous carcinoma and keratinocyte models (Frijns et al., 2012; Kashyap & Rabinovitz, 2012; Mariotti et al., 2001), and prostate epithelial cells migrate more readily without HDs (Schmidt et al., 2022). On the other hand, laminin-332 is expressed in triple-negative breast carcinomas and induces motility and invasion of breast carcinoma cells through integrin α3β1 (Carpenter et al., 2009; Kwon et al., 2012), while integrin β4 promotes carcinoma migration and invasion in experimental models (O’Connor et al., 1998; Shaw et al., 1997) and is enriched in basal-like breast tumors, in which an integrin β4-associated gene signature predicts earlier recurrence and shorter survival (Lu et al., 2008). Laminins and their receptors are also upregulated in claudin-low tumors (Gao et al., 2024), and high integrin α6β4 expression has been associated with poor prognosis in several carcinomas (Stewart & O’Connor, 2015). Our data are in line with this latter view, showing that that increased matrix stiffness promotes HD abundance in breast cancer cells. Furthermore, TNS4, which we found to localize to HDs and contributes to their structural integrity, supports cell proliferation potentially through its role in maintaining the keratin network anchored at HDs. Thus, within a stiff, high-tension matrix, the HD–keratin axis may promote cell proliferation by providing mechanical protection of the cell nucleus, as discussed above. Signaling by integrin α6β4 may in addition be separable from HD formation, as indicated by the finding that stiffness-induced malignant behavior of MCF10A cells in 3D required integrin β4 signaling although ligand-poor stiff matrices were proposed to hamper integrin α6β4 organization into HDs (Chaudhuri et al., 2014).

Matrix stiffness increased TNS4 protein levels without a corresponding increase in mRNA levels, suggesting post-transcriptional control. This is consistent with our previous findings that stiffness enhances HMGCS1 protein levels without altering its mRNA (Göransson et al., 2025). Our data suggest that TNS4 associates with calcineurin. Calcineurin dampens β4 phosphorylation, at least in part indirectly, and thereby supports HD stability (Kashyap & Rabinovitz, 2012; te Molder & Sonnenberg, 2015), whereas growth-factor-activated kinases phosphorylate β4 to disassemble HDs (Frijns et al., 2012; Mariotti et al., 2001; Rabinovitz et al., 2004). A TNS-4–calcineurin interaction could therefore protect HDs by recruiting the phosphatase to integrin β4, which predicts increased integrin β4 phosphorylation upon TNS-4 depletion. Such a function would link a mechanically regulated adaptor to calcium-dependent control of HD stability. An alternative mechanism could involve the replacement of TNS-4 by Tensin-3 at HDs upon TNS-4 knock-down, as Tensin-4 has been shown to replace Tensin-3 from the integrin β1 cytoplasmic tail in FAs (Katz et al., 2007). However, we have not been able to detect Tensin-3 at HDs in our cell models .

In summary, our findings establish matrix stiffness as a key regulator of HDs in breast cancer cells and identify TNS-4 as a critical determinant in preserving HD integrity and the keratin network that supports stiffness-induced malignancy. Together these findings uncover a TNS4–HD–keratin axis as a link between stiffness and malignant behavior highlighting a potential therapeutic vulnerability in stiff breast tumors.

## Materials and Methods

### Cell culture

MCF10A and MCF10CA1a cells were all obtained from the Barbara Ann Karmanos Cancer Institute, Michigan, United States. MCF10CA1a Cells were maintained in DMEM/F12 (11320-074 Gibco) media supplemented with 5% horse serum (16050-122 Gibco), 10 mM HEPES (15630-056 Gibco), and 0.029 M sodium bicarbonate (25080-094 Gibco). MCF10A cells were cultured in the same medium as MCF10CA1a but supplemented with additional 10 ug/ml insulin (I5500 Sigma Aldrich), 20 ng/ml hEGF (PHG0300 Gibco), 1 µg/ml hydrocortisone (H0888 Sigma Aldrich) and 100 ng/ml cholera toxin (C8052 Sigma Aldrich). T47D and hTERT-HME1 cells were from the American Type Culture Collection (ATCC). T47D were maintained in RPMI 1640 (A10491-01 Gibco) supplemented with 2 mM L-Glutamine (25030-024 Gibco) and 10 % FBS. The hTERT-HME1 cells were kept in MEBM media (CC-3153 Lonza)) supplemented with MEGB additives (CC-4136 Lonza) excluding the gentamycin/amphotericin B mix. HCC1143 cells were kindly provided by Bob van de Water, Leiden University, The Netherlands. HCC1143 cells were cultured in RPMI 1640 Medium (ATCC modification) (A1049101 Gibco) with 10% FBS. All cell lines tested negative for mycoplasma contamination. Cells were maintained at 37°C and 5 % CO2 in their respective growth medium without antibiotics. For hydrogel cultures, penicillin/streptomycin (15140-122 Gibco) was added to the regular culture medium at the time of cell plating.

### Stable cell line generation

#### Plasmid-based stable transfection followed by antibiotic selection

A total of 150 000 HCC1143 cells were seeded into each well of a 6-well plate in 2 ml culture medium. After 24 h, cells were transfected with 2 µg of pEGFP-C3 (Clontech) or TNS4-EGFP, a kind gift from Johanna Ivaska, University of Turku, Finland (Muharram et al., 2014)was transfected into HCC1143 cells with 3 µl lipofectamine 3000 and 4 μl P3000 reagent (L3000015 Invitrogen), following the manufacturer’s instruction. At 24 h post transduction, cells were selected with 1 mg/mL G418 (A1720 Sigma Aldrich). After 7 days of selection, cells were harvested and EGFP-positive populations were isolated by fluorescence-activated cell sorting using a BD FACSAria system. Sorted cells were subsequently maintained and expanded in culture medium supplemented penicillin/streptomycin and 100 µg/ml G418.

#### Lentiviral transduction followed by antibiotic selection

Five third-generation lentiviral expression plasmids encoding N-terminally FLAG-tagged and C-terminally EGFP-fused human TNS4 (RefSeq NM_032865.6) variants under the control of a cytomegalovirus (CMV) promoter, alongside an mPGK-driven neomycin resistance cassette, were cloned by VectorBuilder. The five constructs comprised full-length TNS4 (amino acids 1–715; ID: VB250420-1374djz) and four domain-deletion mutants: a C-terminal PTB-domain deletion mutant (amino acids 1–580; ID: VB250420-1378sgt), an isolated PTB-domain fragment (amino acids 567–715; ID: VB250507-1078jdx), an N-terminal fragment lacking both the SH2 and PTB domains (amino acids 1–223; ID: VB250505-1594sbm), and an N-terminal deletion mutant retaining the central, SH2, and PTB regions (amino acids 223–715; ID: VB250507-1064xsc). Full-length TNS4 and PTB-containing constructs carried two synonymous nucleotide substitutions (E626E and L631L) that did not alter the encoded amino acid sequence. All plasmids were verified by Sanger sequencing before lentiviral packaging.

HCC1143 cells were seeded in 24-well plates at 2×10^5 cells per well and transduced with lentivirus (titer >1×10^8 TU/ml) at a multiplicity of infection (MOI) of 5. After 24 h, the virus-containing medium was aspirated, and cells were washed once with phosphate-buffered saline (PBS) before adding fresh RPMI 1640 Medium (ATCC modification) supplemented with 10% fetal bovine serum (FBS). Transduced cells were then selected with 100 µg/ml G418 for 2 weeks.

### Hydrogel preparation and culture

Hydrogels used in this study were either prepared in-house (400Pa or 5000Pa) or bought from Matrigen (500Pa or 8000Pa). In-house polyacrylamide-based hydrogels were prepared as previously described (Johnson et al., 2007) on 50 mm glass coverslips (631-0178 VWR) or in 24 well glass bottom plates (P24G-0-13-F MatTek). Briefly, glass surfaces were activated with 3-aminopropyltrimethoxysilane (281778 Sigma Aldrich) followed by 0.5% glutaraldehyde (G7776 Sigma Aldrich). Solutions of 40% acrylamide (131-0140 BioRad) and 2% bis-acrylamide (161-0142 BioRad) were mixed with 0.5M HEPES, pH 4.22, and H_2_O and *N*-succinimidyl ester of acrylamidohexanoic acid (N6 crosslinker, custom synthesized by Anthem Biosciences Pvt. Ltd., Bangalore India) was added. The final concentration of acrylamide/bis-acrylamide was 5.5%/0.15% for 5000 Pa gels and 3%/0.05% for 400 Pa gels. Solutions were degassed in a vacuum chamber (5305-0609 Nalgene) for 30-60 min before polymerization was initiated with N, N, N’, N’-tetramethylethylenediamine (TEMED, 161-0801 BioRad), and ammonium persulfate (Sigma Aldrich). A drop of polyacrylamide solution was put on the activated glass surface and a ClearVue rain clear (Turtle Wax) treated coverslip was carefully placed on top. Following polymerization, the top coverslip was removed and the gel was conjugated with growth factor-reduced reconstituted basement membrane (rBM) (356230 Corning, or 3533 Biotechne, 0.14 mg/ml) in 50 mM HEPES, pH 8.0 for 4 hours on ice. The unreacted N6 crosslinker was then quenched in ethanolamine (411000 Sigma Aldrich, 1:100 in 50 mM HEPES, pH 8.0) for 30 min before gels were washed thoroughly in cold PBS. A final wash in cell culture media with penicillin/streptomycin was then performed just before cell plating. Commercial 0.5 kPa (SW24G_EC-0.5 Matrigen) or 8 kPa (SW24G_EC-8, Matrigen) gels were conjugated with growth factor reduced rBM (356230 Corning) (0.14 mg/ml in 50 mM HEPES, pH 8.0) o/n at 4°C before quenched, washed, and used as described for in-house gels. In some experiments, cells plated on hydrogels were overlaid with 0.2 mg/ml growth factor-reduced rBM (Corning or Biotechne) 6-18h after cell plating to facilitate 3D morphogenesis. Media was changed to fresh culture media with pen/strep, and rBM (0.2 mg/ml) every second day until the end of the experiment.

### Immunoblot

Cells were washed twice in ice-cold PBS and lysed in Strong RIPA buffer (10mM Tris-HCl-pH 7.5, 150mM NaCl, 1% Triton X100, 0.5% Na Deoxycolate, 0.1% SDS, 2mM EDTA) with Complete protease inhibitor cocktail (1697498, Roche) and phosphatase inhibitors (P0044 Sigma). The Lysates were clarified by centrifugation at 12,000 × g for 15 min at 4°C. Protein concentrations were determined using Pierce BCA Assay kit (23225, ThermoFisher). Equal amounts of denatured proteins were then subjected to 10 % SDS-PAGE (SDS-polyacrylamide gel electrophoresis) using molecular weight markers (26619 or 26616, Thermo Scientific) and transferred to PVDF membranes. Membranes were blocked in 5 % nonfat milk (70166, Sigma) in TBST (20 mM Tris, 150 mM NaCl, 0.1% Tween-20, pH 7.4) for at least 1 h at room temperature before incubated with anti-TNS4 antibody (SP83, MA5-16355, ThermoFisher, rabbit IgG, 1:1000), anti-vinculin antibody (V9131 Sigma, mouse IgG, 1:500000), anti-pan-calcineurin A antibody (2614, Cell signaling, rabbit IgG, 1:1000) or anti-Actin (JLA20, DSHB, mouse IgM, 1:5000) overnight at 4°C. Membranes were washed in TBST and then incubated with HRP-conjugated anti-rabbit IgG (715-035-150 Jackson ImmunoResearch, 1:3000), or anti-mouse IgG (115-035-020 Jackson ImmunoResearch, 1:3000), or anti-mouse IgM secondary antibody (115-035-144 Jackson ImmunoResearch, 1:3000) for 1 h at rRT. Bands were visualized using chemiluminescence (ECL) reagent (Pierce Thermo scientific) according to the manufacturer’s instructions. Chemiluminescent bands were detected using a ChemiDoc gel imaging system (BioRad). Image Lab analysis software (Version 6.0.1, BioRad) was used for the densitometric analysis of immunoblots.

### RNA isolation and Real-time PCR

The level of TNS4 mRNA was determined in cells cultured on hydrogels for 3-5 days. Total RNA was isolated on ice using the RNeasy Plus mini kit (74134 Qiagen). Briefly, samples were washed once in ice-cold PBS before being lysed in buffer RLT. Lysates were transferred to tubes and vortexed before mixed with 70% ethanol. Mix was loaded onto a RNeasy spin column and RNA was washed once in buffer RW1 and twice in buffer RPE before eluted in RNase-free water. RNA concentrations were determined and an equal amount of RNA was converted to cDNA using TaqMan™ Reverse Transcription Reagents (N8080234 Applied Biosystems). Quantitative analysis of gene expression was then performed using the KAPA SYBR fast ABI Prism kit (KK4605 Sigma Aldrich) on an Applied Biosystems 7500 fast real-time PCR system using the following primers: TNS4 forward: 5’-ACCATGAAGTTCGTGATG - 3’, TNS4 reversed: 5’-CGGTATGAAGAGCTGTCC - 3’, Actin forward: 5’-CACCATTGGCAATGAGCGGTTC - 3’, Actin reversed: 5’-AGGTCTTTGCGGATGTCCACGT -3’. Ct-values of the gene of interest were normalized to actin Ct values and expressed relative to control according to the 2^(-delta delta Ct) method.

### siRNA transfection

Cells were transfected with siRNA (10 nM) using Lipofectamine RNAiMAX transfection reagent (13778 Invitrogen) according to the manufacturer’s instructions for the fast-forward method on to plastic plates or hydrogels. The efficiency of gene knockdown was confirmed by immunoblot. The siRNAs were synthesized by Dharmacon and Genepharma and the target sequences were as follows:

TNS4 si2: AGAUCAAGGUGCCACGAUU, TNS4 si4: AAACAUCACCCGAGAGCAA, TNS4 oligo D si: GAGCAGGGCAUCACUCUGA. TNS4-EGFP is resistant to TNS4 oligo-D siRNA through introduction of silent point mutations (Muharram et al., 2014). AllStars Negative Control siRNA (SI03650318 Qiagen) was used as negative control in all siRNA experiments.

### Cell proliferation assay

Cells were treated and cultured on in-house prepared 5 kPa hydrogels for the specified time, then incubated at 37°C for 1 h with 40 µM Edu (Invitrogen). After fixation, EdU incorporation was detected using a Alexa Fluor™ 488 dye ™ Click-iT™ EdU Cell Proliferation Kit for Imaging (10348924 Invitrogen) or Alexa Fluor™ 647 dye ™ Click-iT™ EdU Cell Proliferation Kit for Imaging (10063724 Invitrogen) following the manufacturer’s protocol. Images were acquired using a Nikon Ti inverted microscope with a Nikon 20x/0.75 objective. The microscope was equipped with an Andor Zyla 4.2+ camera (fps at 2048×2048 pixels with pixel size 6.45 µm and QE 82%), a SpectraX LED light source, and the NIS-Elements software. The fraction of EdU positive cells relative to total cells was analyzed using CellProfiler 4.2.6.

### Withaferin A treatment

Cells were first cultured on 5 kPa hydrogels for 2 days, after which the medium was replaced with cell culture medium containing either 4 µM Withaferin A (681535 Sigma-Aldrich) or an equivalent volume of DMSO as a control. Cells were then incubated for an additional 48 hours prior to fixation.

### Immunofluorescence labelling

Cells were fixed in 2% PFA (F1635 Sigma Aldrich) permeabilized in 0.1% Triton X-100 (T8787 Sigma Aldrich) in PBS for 20 min at RT. Cells were then blocked in 5% BSA (A2153 Sigma Aldrich) in PBS for at least 1 h before incubated with primary antibodies overnight at 4°C. The following primary antibodies and dilutions were used; TNS4 (SP83, MA5-16355, ThermoFisher, rabbit IgG, 1:100), integrin β4 (clone 3E1, MAB1964, Millipore, mouse IgG, 1:200), Paxillin (5H11, AHO0492, ThermoFisher, mouse IgG, 1:100), vinculin (hVin-1, V9264, Sigma, mouse IgG, 1:200), Plectin (GP21, Progen, guinea pig pab, 1:300), CK8 (TROMA-I, DSHB, rat IgG, 1:300), CK7/8 (CAM5.2, 790-4555, Roche, mouse IgG, 1:4), Phospho-Myosin Light Chain 2 (Ser19) (3671, Cell signaling, rabbit IgG, 1:150), vimentin (D21H3, 5741, Cell signaling, rabbit IgG, 1:100), integrin β4 (450-11A, mouse IgG, 1:100; (Kennel et al., 1990)), integrin α6 (GoH3, rat IgG, 1:200; (Sonnenberg et al., 1987). Cells were washed once in PBS and then incubated with appropriate secondary antibodies; AF647-conjugated goat anti-mouse (A-21242, Invitrogen, 1:400), AF647-conjugated donkey anti-rat (712-605-153, Jackson ImmunoResearch, 1:400), AF568-conjugated goat anti-mouse (A-11031, Invitrogen, 1:400), AF488-conjugated goat anti-rabbit (A-11008, Invitrogen, 1:400); AF488-conjugated donkey anti-guinea pig pab; or AF488-conjugated goat anti-mouse (A-11029, Invitrogen, 1:400) for 2 h at RT. Cells were stained with Hoechst 33342 (14533 Sigma Aldrich, 1:1000) and AF568-phalloidin (A-11029 Thermo Scientific, 1:500).

### Imaging

The confocal images were acquired in Z-stack using a Nikon AX inverted single point confocal microscope with a Nikon 60x water-immersion objective (Plan Apo VC DIC N2) and Galvo scanner. For the images acquired using a spinning disc confocal Nikon Ti2 inverted microscope with a Nikon 20x/0.75 air objective was used. The microscope was equipped with a CrestOptics spinning disc (50 μm pinholes, 250 μm spacing), a back-illuminated sCMOS camera (Photometrics Prime 95B camera, 95% QE, 11um pixels), a Lumencore Celesta light source, and the NIS-Elements software.

### Image analysis

For HD quantification, individual cells were segmented using CellProfiler software based on nuclear and F-actin staining. HDs within these segmented cells were identified by immunolabeling for integrin β4. Thresholded objects detected in the integrin β4 channel were quantified to determine either the number or the integrated intensity of HDs per cell. Due to differences in HD morphology between CA1a and HCC1143 cells, HD number was quantified for CA1a cells, while integrated intensity was measured for HCC1143 cells.

To quantify FAs, individual cells were identified based on nuclear and F-actin staining. FAs were marked by vinculin immunolabeling and segmented using CellProfiler software. Thresholded objects detected in the vinculin channel were quantified to determine the number of FAs per cell.

CellProfiler software was used to quantify the integrated intensity of pMLC within the cytoplasm of individual cells, as defined by nuclear and F-actin staining.

To quantify phenotypic changes in nuclei, Z-stack images were acquired and then segmented using Imaris software based on Hoechst nuclear staining. Nuclear volume, solidity index, and sphericity were measured to assess morphological changes. The definitions of the solidity index and sphericity was as previously described (Granero-Moya et al., 2024).

### GFP-Trap pull down and sample preparation for Mass Spectrometry

HCC1143 cells stably expressing EGFP or wt TNS4-EGFP were lysed in Nonidet P-40 buffer (20 mM Tris-HCl, pH 7.5, 100 mM NaCl, 1% Nonidet P-40, and protease inhibitors) and centrifuged at 14,000 × *g* for 60 min at 4°C. Equal amounts of total protein were incubated with GFP-Trap agarose beads (Chromotek) for 6 h at 4°C with continuous rotation.

Beads were heated for 7 minutes at 95° C in 1x S-Trap Lysis buffer (5% SDS, 50 mM TEAB pH 8.5) supplemented with 5 mM TCEP and 20 mM chloroacetamide. After loading TFA-acidified samples on S-Trap Micro spin columns (Protifi, NY, USA) and washing with TEAB/methanol wash buffer according to the manufacturer’s instructions, proteins were digested overnight at 37°C with trypsin (Sigma-Aldrich; 2 µg per sample). Peptides were eluted, vacuum-dried and stored at -80° C until LC-MS/MS analysis.

### Mass Spectrometry

Peptides were resuspended in 2 % formic acid and 2 % aliquots were injected on the LC-MS/MS system, consisting of an Orbitrap Astral mass spectrometer (Thermo Scientific) connected to a Vanquish Neo nano-LC system (Thermo Scientific). The Vanquish Neo was operated in trap-and-elute mode and peptides were loaded onto a Pepmap 100 C18 5µm trap column (300µm x 5mm, Thermo Scientific) before separation on the analytical column (AUR3-25075C18-XT, 1.7µm/75µm x 25cm, IonOpticks AU) mounted into an Easyspray ion source (Thermo Scientific) with 1600V spray voltage applied. The column was heated to 50^°^ C and the flow rate was set to 0.75 µL/min at the start of the method to minimize delay time. Solvent A was 0.1% formic acid/water and solvent B was 0.1% formic acid/80% acetonitrile. Peptides were eluted at a flow rate of 0.4 µL/min in a 18-min effective gradient, containing a non-linear increase from 8% to 45% solvent B, followed by a 0.4-min ramp to 99% solvent B and 3.4-min wash at 0.75 µL/min flow rate at the end. The Orbitrap Astral was run in data-independent acquisition (DIA) mode, with full MS scans being collected in the Orbitrap analyzer with 240,000 resolution at *m/z* 200 over a 380-980 *m/z* range. Default charge state was 2+, the normalized AGC target was set to 500% (equivalent to 5e6 charges) and the maximum injection time was 5 ms. For DIA MS2, a normalized HCD collision energy of 25% was applied to a 380-980 m/z precursor range using non-overlapping isolation windows of 2Th, with window placement optimization turned on. Scans were acquired in the Astral analyzer over a 100-1000 *m/z* range, with the normalized AGC target set to 500% (equivalent to 5e4 charges) and a maximum injection time of 3 ms.

### Proteomics data analysis

Proteome data (RAW files) were analyzed with DIA-NN (version 2.2.0) (Tyanova et al., 2016)using mostly default settings. A spectral library was generated from the Uniprot human database (version 2025_01, 20,421 entries without isoforms) by selecting ‘FASTA digest for library-free search’; Trypsin/P was selected as protease specificity allowing a maximum of 1 miscleavage; N-terminal excision (M) and carbamidomethylation (C) were selected as variable and fixed modifications, respectively, and ‘match between runs’ was applied. Protein group abundances were loaded into Perseus (version 2.1.6.0) (Demichev et al., 2020). Abundances were Log2-transformed and filtered for 3 out of 3 valid values in at least one sample group (consisting of 3 replicates). Missing values were replaced by an imputation-based normal distribution using a width of 0.3 and a downshift of 1.8. Proteins significantly enriched during immunoprecipitation were determined using a t-test with p<0.05 and ^2^Log abundance ratio [x/y] ≥ 1.0 as cutoff values.

### Immunoprecipitation

Lysates from HCC1143 cells overexpressing TNS4-EGFP (1 000 µg protein at 1 µg/µl) were pre-cleared with 30 µl Protein G Plus beads (G3120, Santa Cruz) and 2 µg goat anti-mouse IgG (115-005-0033, Jackson ImmunoResearch) for 1 h at 4 °C with rotation. After centrifugation (12 000 × g, 1 min, 4 °C), 20 µg of lysate was reserved as input. The remaining supernatant was divided into two 500 µl aliquots. One aliquot was incubated with 2 µg of agarose-conjugated anti-GFP antibody (sc-996 AC Santa Cruz). The other, a negative control, was incubated with 2 µg of mouse IgG and 30 µl Protein G beads. Both were rotated overnight at 4 °C. Beads were pelleted, washed three times with 1 ml lysis buffer, and drained completely. Bound proteins were eluted in 40 µl 2× SDS-PAGE loading buffer and boiled. 35 µl of each eluate and the input were resolved by SDS-PAGE and analyzed by immunoblotting using an anti-pan-calcineurin A antibody (2614 Cell signaling, 1:1000).

### Statistical analysis

All data visualization and statistical analysis were performed in GraphPad Prism software version 11 and the statistical tests are specified in figure legends.

## Acknowledgements

Onno Bleijerveld (NKI Proteomics Facility, The Netherlands Cancer Inst.) is thanked for performing the mass spectrometry. Imaging was performed at the Live Cell Imaging Core Facility and Nikon Center of Excellence at Karolinska Institutet. This study was supported by grants to SS and RF from The Swedish Research Council (2021-01139; 2025-02428; and 2023-02311); The Swedish Cancer Society (23 2856 Pj; 26 5781 Pj 01; and 232891 Pj); and to SS from Radiumhemmets forskningsfonder (201353 and 241363).

## Author contributions

F.Y. conceived, designed and conducted experiments, and analyzed most of the data, including all immunoblot analyses, image acquisition, qPCR analysis, proliferation analyses, plasmid-based stable cell line generation, and all image analyses except for 3D nuclear quantification. F.Y. also compiled all data and figures and drafted the manuscript. Z.L. and R.F. contributed to the Lentiviral transduction based stable cell line generation. S.G. contributed to the experimental design. J.H. performed the quantification of 3D nuclear images. A.S. provided reagents, critical expertise and proteomics data. S.S. conceived and supervised the study, provided funding and edited the manuscript. All authors reviewed and approved the final manuscript.

## Supplementary figure legends

**Supplementary Figure 1.**
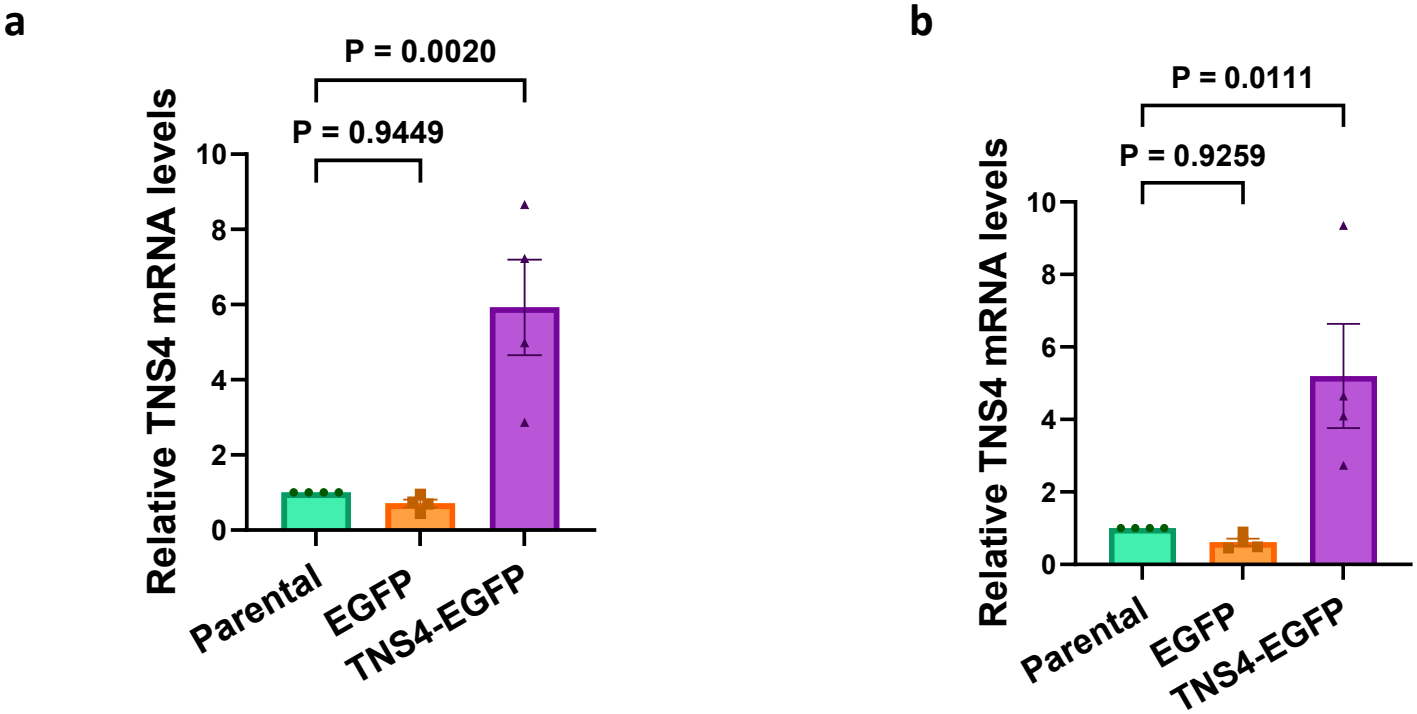
TNS4-EGFP overexpression Increases TNS4 mRNA levels in HCC1143 Cells. a, Relative TNS4 mRNA levels in HCC1143 parental, EGFP-OE, and TNS4-EGFP-OE cells cultured on 0.4 kPa hydrogels, data were normalized to actin and expressed relative to parental cells. Bars represent mean ± SEM and p-values determined by one-way ANOVA. **b,** Relative TNS4 mRNA levels in HCC1143 parental, EGFP-OE, and TNS4-EGFP-OE cells cultured on 5 kPa hydrogels, normalization and analysis as **(a).** Data in **a** and **b** are derived from four independent biological experiments.

**Supplementary Figure 2.**
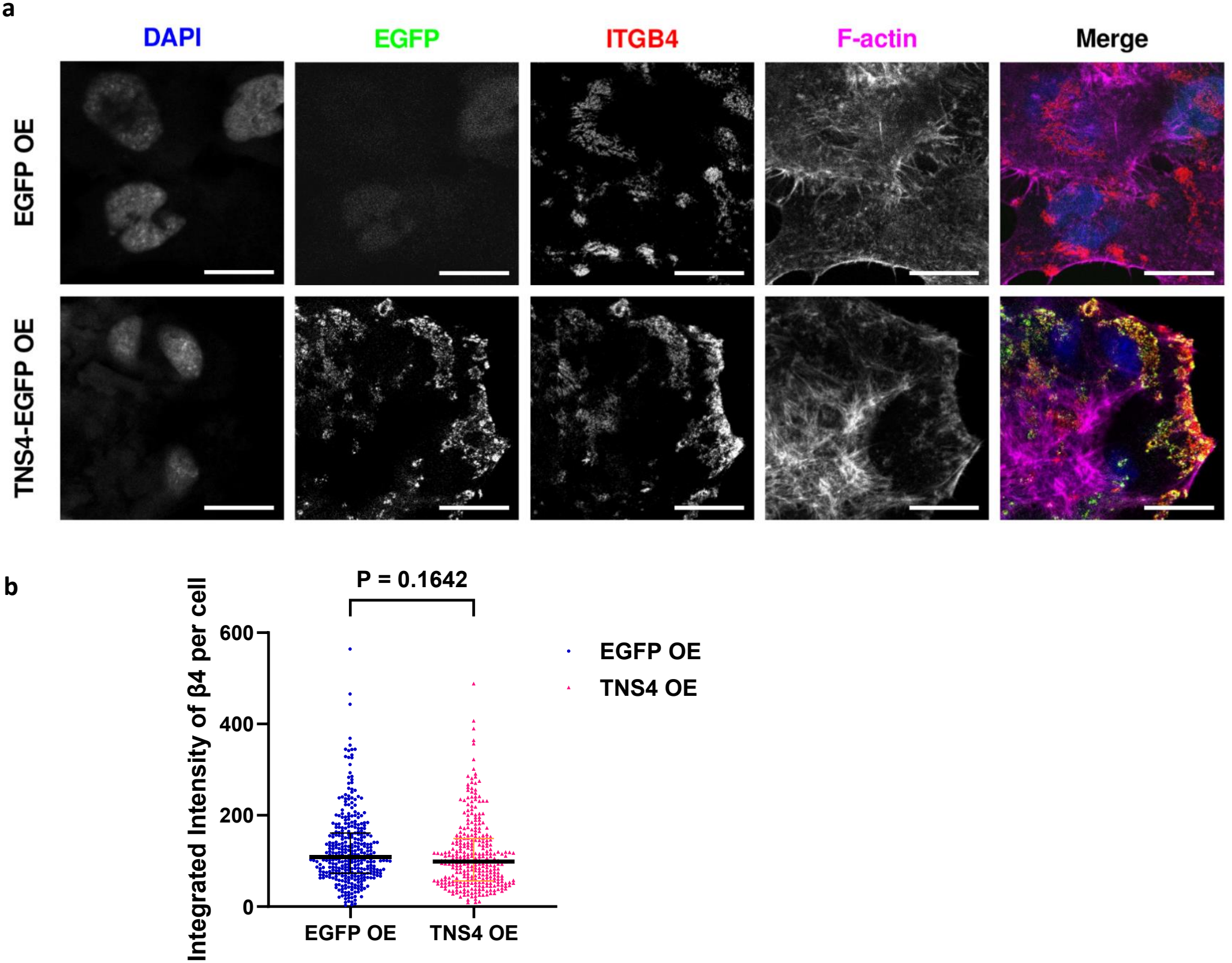
Tensin-4 overexpression is insufficient to promote hemidesmosome formation. a, Confocal images of EGFP-expressing or TNS4-EGFP–expressing HCC1143 cells cultured on 5 kPa hydrogels for 3 days, immunolabeled for integrin β4 (red) with nuclei (blue) and F-actin (magenta) staining. Hydrogels used in **a** were coated with 0.14 mg/ml rBM. **b,** Quantification of integrated intensity of integrin β4 per cell in HCC1143 overexpression cells. Bars show median ± quartiles, with p-values determined by Unpaired t-test. Data in **b** are derived from three independent biological experiments. Scale bars, 20 µm.

**Supplementary Figure 3.**
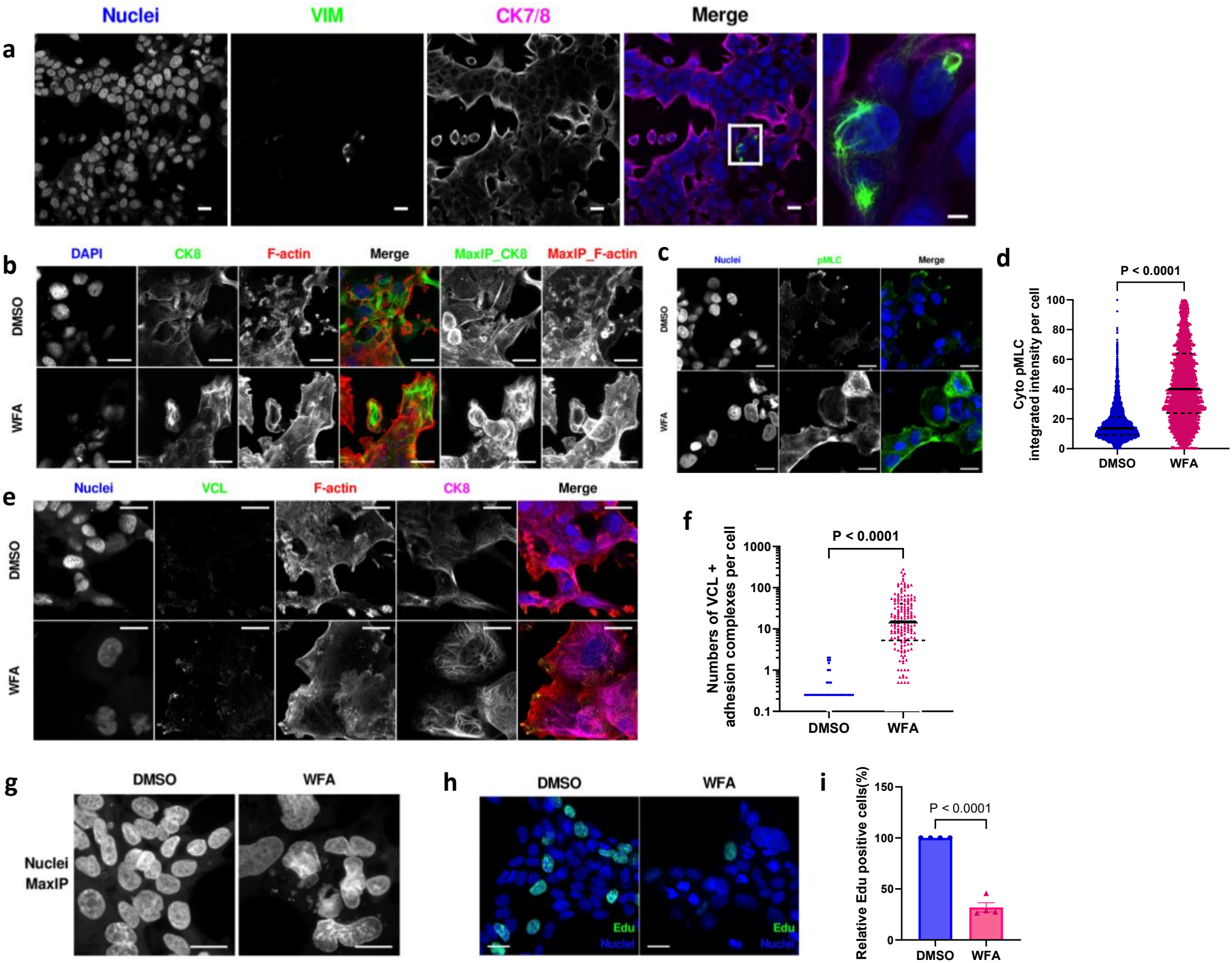
Keratin network disruption promotes contractility and suppresses proliferation in breast cancer cells. a, Representative images of immune-fluorescently labelled Vimentin (green) and CK7/8 (magenta) for CA1a cells, along with nuclei (blue) staining. The mean fraction of vimentin positive cells was 5.8 % across 3 biologically independent experiments. **b,** Single-plane confocal images of CA1a cells treated with control (DMSO) or 4 µM WFA for 48 hours, immunolabeled for CK8 (green), F-actin (magenta), and nuclei (blue) using Z-stack imaging (left). Maximum intensity projection (MaxIP) images of CK8 (green) and F-actin (red) from the Z-stacks shown in the right panel. **c,** Representative images of CA1a cells treated with control (DMSO) or 4 µM WFA for 48 hours, labeled for pMLC (green), and nuclei (blue). **d,** Quantification of integrated intensity of cellular pMLC in CA1a cells. N=3 biologically independent experiments. Bars show median ± quartiles, with p-values determined by Mann-Whitney test. **e,** Confocal images of CA1a cells treated with vehicle (DMSO) or 4 µM WFA for 48 hours, immune-labeled against vinculin (green) and CK8 (magenta), along with nuclei (blue) and F-actin (red) staining. **f,** Quantification of numbers of vinculin positive adhesion complexes per cell in CA1a cells. Data are median ± quartiles, with p-values determined by Mann-Whitney test. Y-axis is plotted on a log10 scale. **g,** Representative Maximum intensity projection (MaxIP) images of nuclei from Z-stack imaging in CA1a cells treated with either control (DMSO) or 4 µM WFA for 48 hours. **h,** Representative images of Edu (green) staining in CA1a cells treated with vehicle (DMSO) or 4 µM WFA for 48 hours. **i,** Quantification of Edu positive cells in CA1a cells. Bars show mean ± S.E.M., with p-values determined by unpaired t-test. In **b-i**, all cells cultured on 5 kPa hydrogels. Data in **d, f,** and **i** are derived from three or more independent biological experiments. Scale bars, 20 µm (main images) and 5 µm (magnified regions).

**Supplementary Figure 4.**
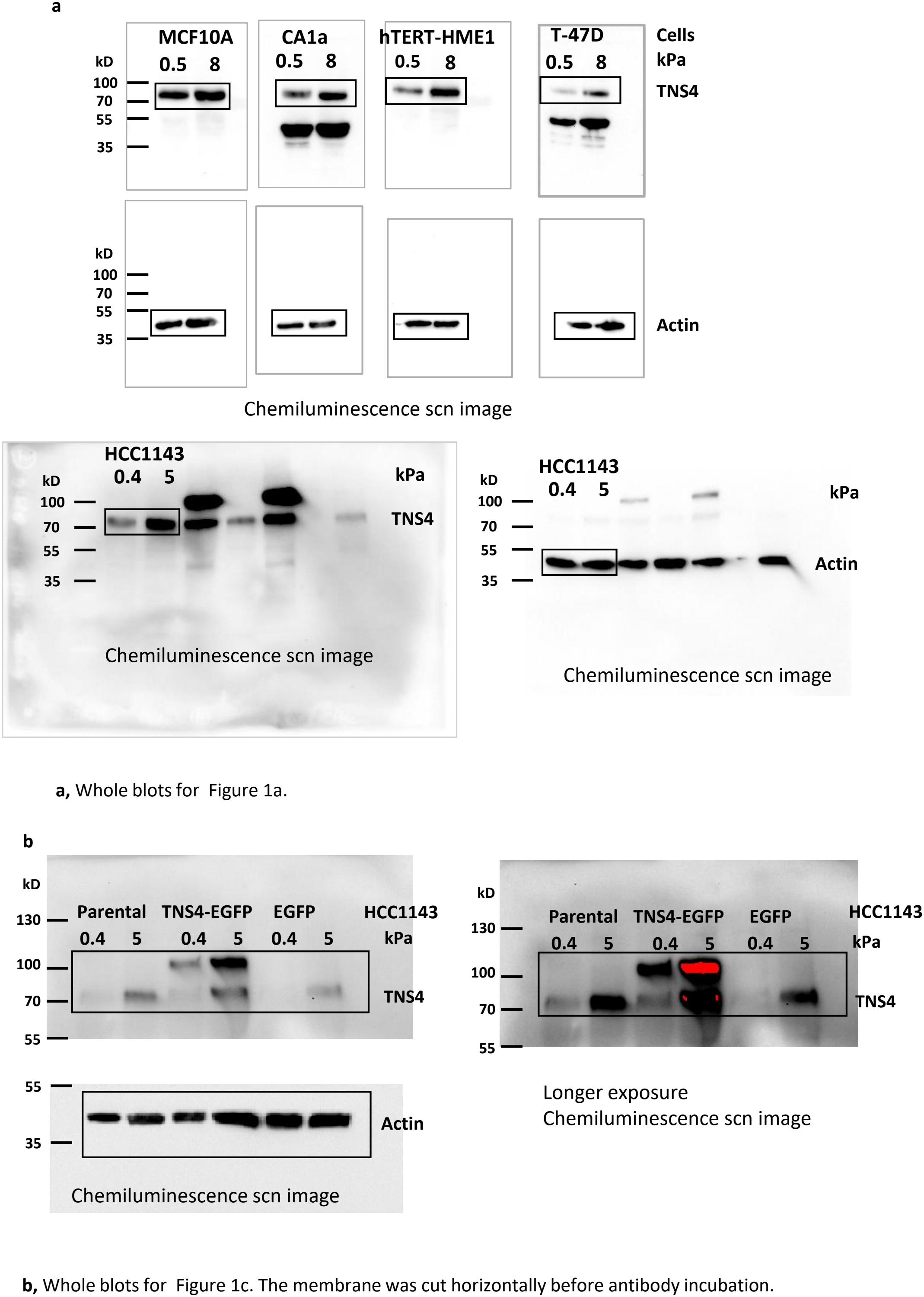
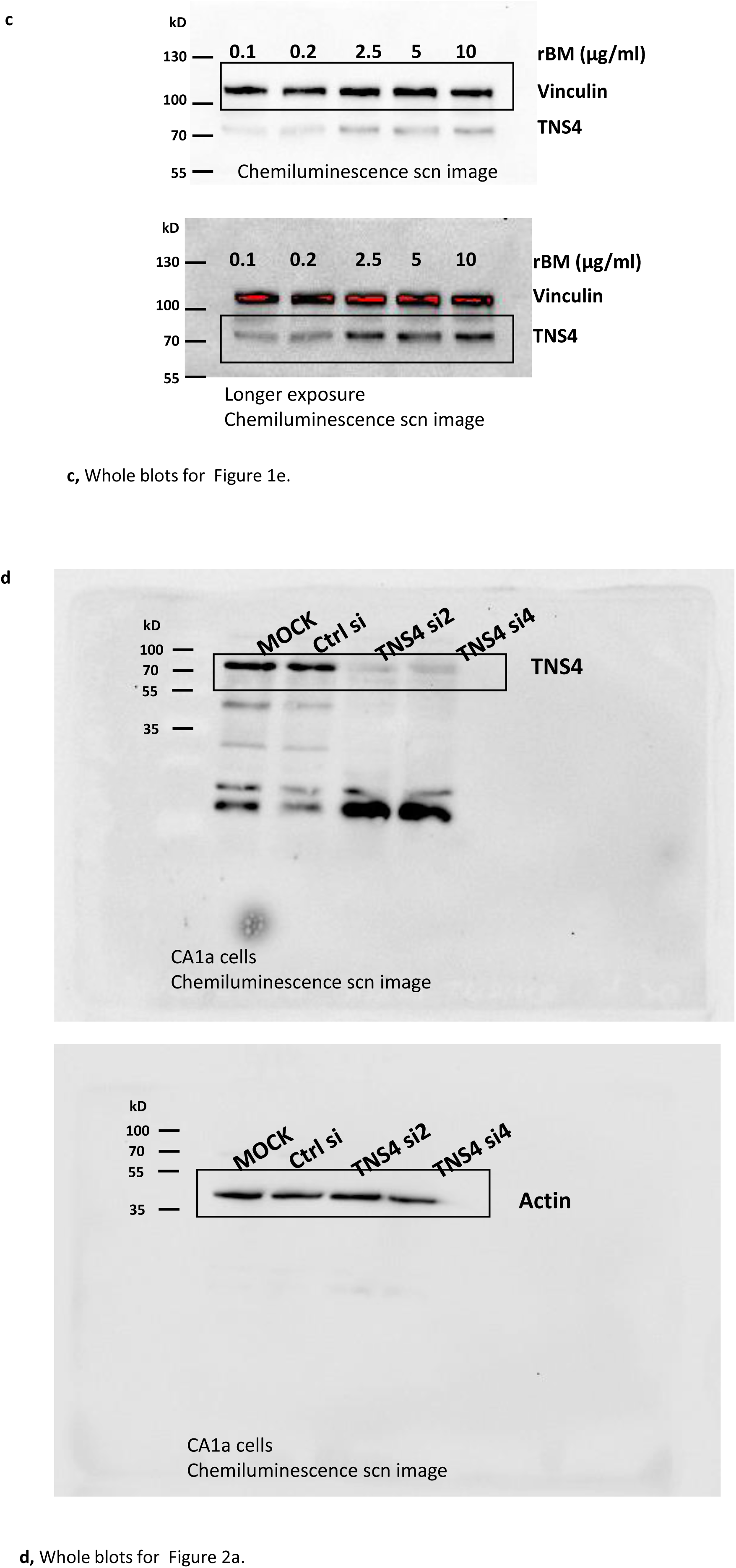
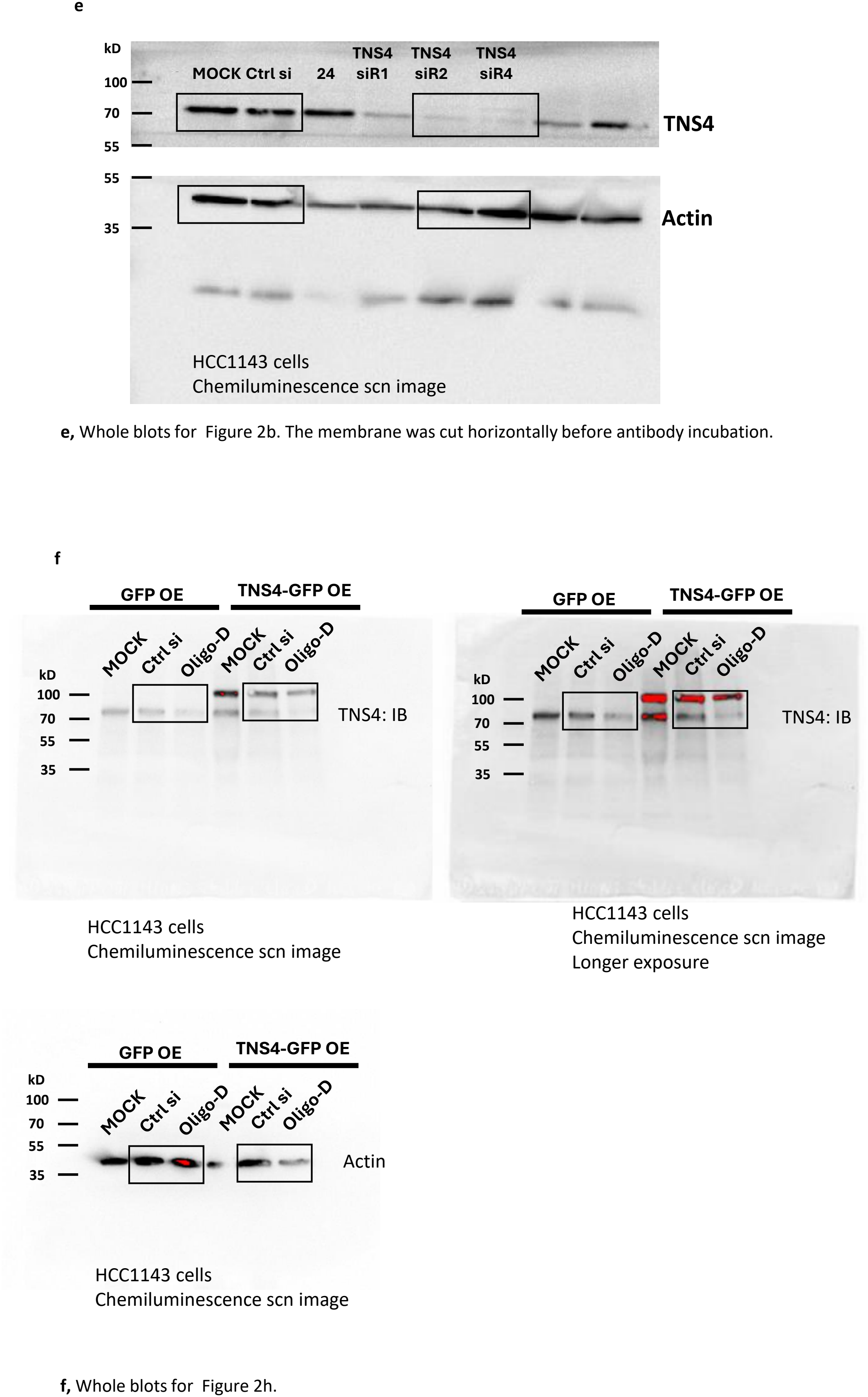
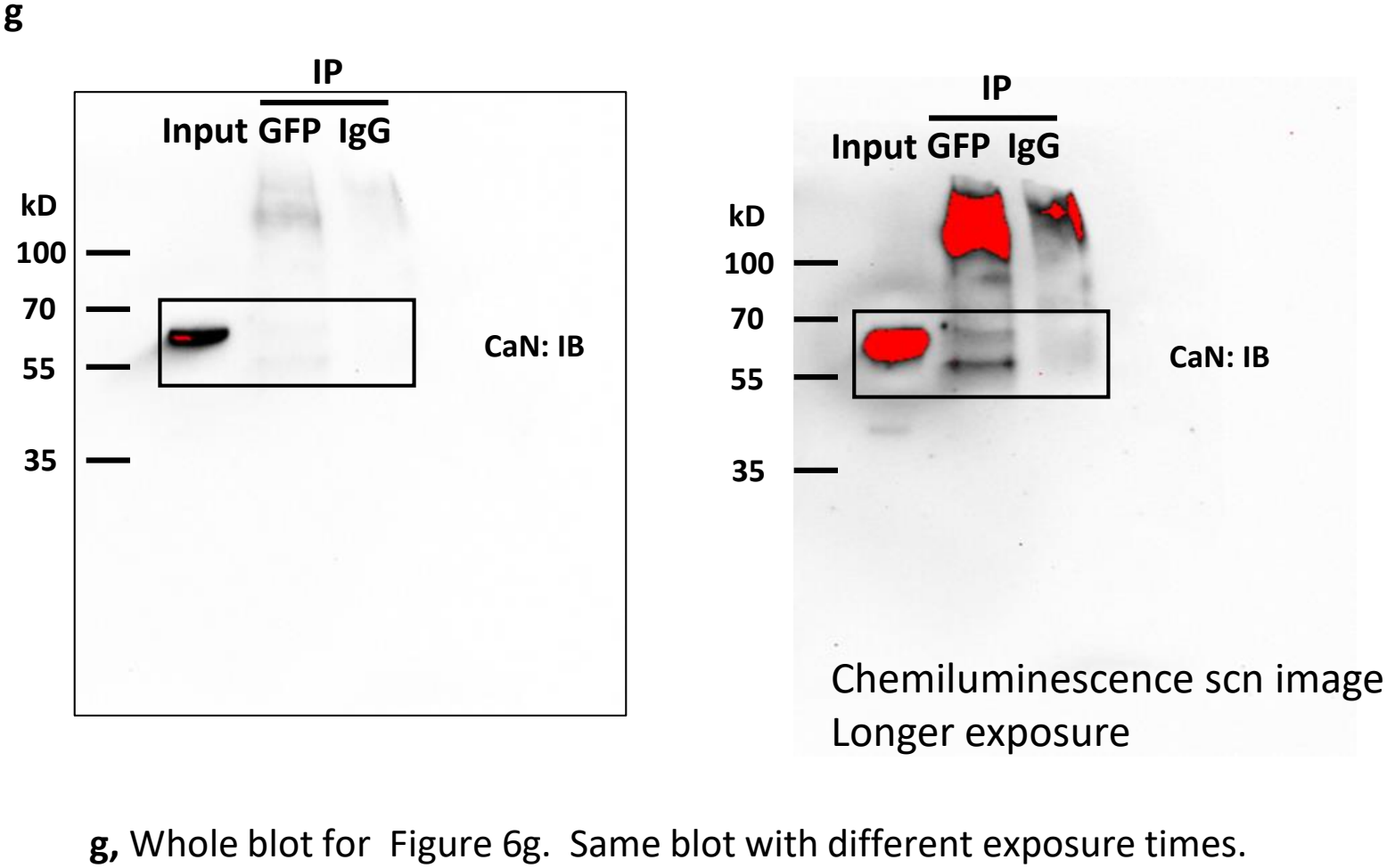
Full immunoblot membranes of blots shown in the indicated figures.

